# Coumarin-based antimicrobial candidates: Structural diversification and integrated *in silico*, *in vitro* and *in vivo* evaluation

**DOI:** 10.64898/2026.12.10.772828

**Authors:** Katarzyna Szwaczko, Adrian Wiater, Bartłomiej Dudek, Malwina Brożyna, Krzysztof Szafrański, Roman Paduch, Adam Junka

**Affiliations:** Department of Organic Chemistry and Crystallochemistry, Institute of Chemical Sciences, Faculty of Chemistry, Marie Curie-Skłodowska University, Gliniana 33, 20-614 Lublin, Poland; (K.S.); Department of Industrial and Environmental Microbiology, Institute of Biological Sciences, Faculty of Biology and Biotechnology, Maria Curie-Skłodowska University, ul. Akademicka 19, 20-033 Lublin, Poland; (A.W.); Platform for Unique Models Application, Department of Translational Technologies, Faculty of Pharmacy, Wroclaw Medical University, 211 Borowska Str., 50-556, Wroclaw, Poland; Department of Organic Chemistry, Medical University of Gdańsk, Al. Gen. J. Hallera 107, 80-416 Gdańsk, Poland; (K.Sz.); Department of Virology and Immunology, Institute of Biological Sciences, Faculty of Biology and Biotechnology, Maria Curie-Skłodowska University, Akademicka 19, 20-033 Lublin, Poland; (R.P.); College of Life Sciences and Medicine, Zhejiang Sci-Tech University, Hangzhou 310018, China

## Abstract

Non-healing wound infections are frequently sustained by such microorganisms as *Staphylococcus aureus*, *Pseudomonas aeruginosa*, and *Candida albicans*. In this study, a structurally diverse library of synthesized and commercially available coumarin-based and organophosphorus compounds and non-coumarin comparators was evaluated for antimicrobial activity against these clinically relevant pathogens. The tested panel included allyl-substituted coumarins, alkyl esters of coumarin-3-carboxylic acid, phosphine oxide derivatives, coumarin phosphonates, and selected non-coumarin comparators, with menthol used as a reference natural compound. Several coumarin-based compounds produced greater reductions in microbial metabolic activity than menthol, with compound II.20 (parent coumarin) being the most effective against *S. aureus*, while compound I.6 (allyl-substituted coumarin) displayed the most pronounced activity against *P. aeruginosa* and *C. albicans*. The organophosphorus derivatives generally showed moderate or limited antimicrobial effects under the tested conditions, potentially reflecting differences in polarity and membrane partitioning. Some compounds increased the TTC-based metabolic signal; for the examined compound-strain combination, this increase was not accompanied by an increase in viable cell counts. The two most promising compounds, **I.6** and **II.20** (parent coumarin), were subsequently evaluated against preformed biofilms. Both reduced biofilm metabolic activity, outperforming menthol in selected species–concentration combinations, although their effects were weaker than those observed against planktonic cells. Live/dead fluorescence microscopy complemented the metabolic assessment. Preliminary safety assessment showed no cytotoxicity according to the applied L929 fibroblast viability criterion at 1 mg/mL and high larval survival in the *in vivo Galleria mellonella* model over the observation period. *In silico* ADME profiling indicated generally drug-like physicochemical properties for the coumarin derivatives, while exploratory molecular docking yielded more favorable scores for **I.6** than for **II.20** or menthol in selected bacterial quorum-sensing receptor models, prioritizing LasR and PqsR for subsequent mechanistic studies in *P. aeruginosa*. Overall, the results identify I.6 and II.20 as promising lead structures for further development of antibiofilm agents targeting wound-associated bacterial and fungal pathogens.

## 1. Introduction

Non-healing infected wounds represent a serious global health issue, frequently associated with bacterial and fungal pathogens such as *Staphylococcus aureus*, *Pseudomonas aeruginosa*, and *Candida albicans*. In non-healing wounds, these microorganisms can form biofilms - microbial communities embedded in a self-produced polymeric matrix. This spatially organized lifestyle promotes a tolerant physiology and limits antimicrobial efficacy, thereby sustaining inflammation and impairing wound repair [1]. Accordingly, routine reliance on topical antibiotic therapy in non-healing wounds is increasingly questioned, given limited activity against biofilm-embedded cells and the risk of selecting resistant subpopulations. Current management therefore emphasizes topical antiseptics as a cornerstone of biofilm-oriented care in case of infected wounds. However, reduced susceptibility and tolerance to certain antiseptics can also emerge, underscoring the need for new anti-biofilm strategies. Hence, the development of novel compounds capable of inhibiting biofilm-associated forms of wound pathogens remains an important research goal. Several structural scaffolds, including, among others, coumarins [2,3], organophosphorus derivatives [4,5], and terpenoids [6], have shown promising antimicrobial and antibiofilm potential.

Coumarins constitute a versatile class of natural and synthetic compounds based on the coumarin scaffold. They are characterized by a broad spectrum of biological activity [7], including antibacterial, antiviral, anti-inflammatory, and anticancer effects. Numerous studies indicate that the introduction of additional α,β-unsaturated fragments into their structure may significantly improve their pharmacological properties and increase their biological activity [8]. Of particular importance is the anti-biofilm activity of coumarins, which have been shown to effectively inhibit the formation of biofilms of such pathogens as *Staphylococcus aureus* or *Escherichia coli*. Their ability to interfere with biofilm makes them valuable candidates in the development of new antimicrobial strategies. For example, combining the coumarin scaffold with a chalcone moiety results in hybrid structures with increased biological activity, especially against *P. aeruginosa* and *E. coli* [9]. The presence of a double C=C bond and C=O groups, C–O groups, and an additional aromatic ring in this type of derivative may influence molecular recognition and biological activity. **Figure 1** illustrates coumarin and its derivatives with confirmed biological activity, such as osthol and imperatorin, as well as the coumarin-chalcone hybrid.

**Figure 1.**
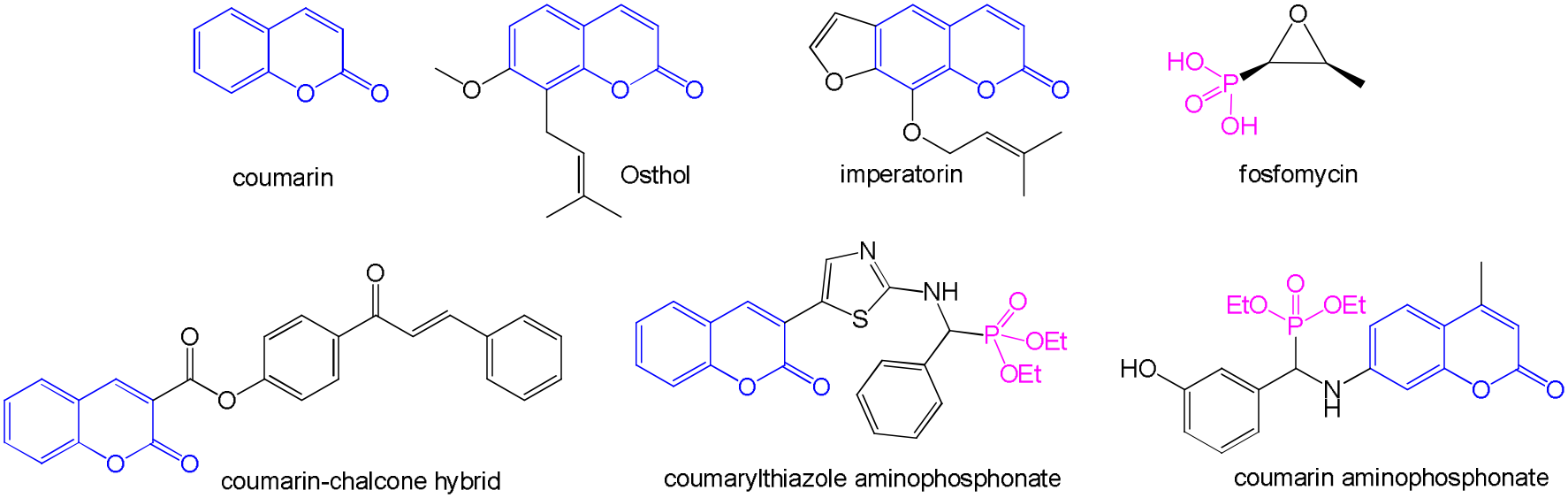
Selected natural and synthetic compounds with coumarin and organophosphorus fragments, providing inspiration for the design of new molecules with antimicrobial activity.

Organophosphorus compounds represent an emerging chemical class with potential antimicrobial activity [10]. Phosphorus is an element essential for life, naturally occurring in numerous biologically important molecules such as nucleotides, phospholipids, and phosphorylated proteins. Phosphorus derivatives have unique physicochemical and pharmacokinetic properties that make them useful in medicinal and pharmaceutical chemistry. Many classes of organophosphorus compounds, including acyclic nucleoside phosphonates, bisphosphonates, and phosphoramides, have already found clinical application as antiviral, anticancer, and bone-protecting drugs. Importantly, some organophosphorus derivatives exhibit antibacterial properties, often through mechanisms that may include disruption of cell membrane integrity or interference with biofilm formation. Their structural diversity, ability to regulate lipophilicity, and capacity for metal-ion coordination make phosphorus-containing compounds attractive scaffolds for the development of new antimicrobial agents. **Figure 1** provides the structure of fosfomycin [11] (a naturally occurring phosphonate), which is a broad-spectrum antibiotic, and α-aminophosphonate [12] derivatives of coumarin with strong activity against *S. aureus* and the ability to degrade biofilm, as well as coumarylthiazole α-aminophosphonate [13] derivatives, which were characterized by the broadest spectrum of antibacterial and antifungal activity.

Ongoing antimicrobial resistance and the clinical difficulty of eradicating biofilm-related infections have intensified the search for alternative anti-microbial agents, including plant-derived constituents of essential oils. Among them, terpenes and terpenoids display broad biological activity and have been reported to inhibit clinically relevant pathogens such as *S. aureus, P. aeruginosa,* and *E. coli* [14]. Their antimicrobial effects depend on molecular structure and may involve interactions with microbial membranes [14].

Building on these premises, in this work we assembled a structurally diverse panel of compounds spanning several classes: (i) allyl-substituted coumarins bearing varied substituents on the fused benzene ring; (ii) phosphine oxide derivatives, including allyl-substituted and dihydrocoumarin analogues; (iii) coumarin phosphonates, including 3-phosphonocoumarins; and (iv) alkyl esters of coumarin-3-carboxylic acid, such as menthyl and citronellyl esters. This diversity was intended to identify structural motifs associated with enhanced antimicrobial and antibiofilm activity.

Next, the compound library was screened against planktonic forms of *S. aureus*, *P. aeruginosa*, and *C. albicans*, and selected compounds were further evaluated against preformed biofilms and subjected to preliminary safety assessment. Menthol served as the comparative benchmark in the biofilm assays. In addition, preliminary ADME profiling was performed to assess physicochemical and predicted pharmacokinetic properties relevant to further compound development. Given the reported interactions of coumarins with bacterial quorum-sensing systems [2], exploratory molecular docking was performed to investigate how modification of the coumarin scaffold influences predicted interactions with selected bacterial regulatory proteins and to prioritize targets for further mechanistic studies. This computational analysis focused on receptors relevant to *P. aeruginosa* and a comparative bacterial receptor model, rather than a common mechanism across the three tested species.

## 2. Materials and methods

### 2.1 Materials and instruments (Chemistry)

Commercially available chemicals were obtained from Sigma-Aldrich and used as received. NMR spectra were recorded using a Bruker AV500 (^1^H 500 MHz, ^13^C NMR 126, ^31^P NMR 202 MHz) spectrometer. All spectra were obtained in CDCl_3_ solutions, and the chemical shifts (δ) were expressed in ppm using internal reference to TMS. Coupling constants (*J*) were given in Hz. The abbreviations of signal patterns were as follows: s, singlet; d, doublet; t, triplet; q, quartet; m, multiplet; b, broad. Thin-layer chromatography (TLC) was done on silica gel (Kieselgel 60, F254 on aluminum sheets, Merck) using UV light (254 nm). The elemental analyses were conducted using a PerkinElmer CHN 2400 analyzer. All column chromatographic separations and purifications were conducted using Merck silica gel 60 (230–400 mesh). Coumarin (**II.20**), *L-*menthol, and citronellol (**II.17**) used for biological assays were purchased from commercial suppliers and used without further purification.

### 2.2 General procedure for the esterification reaction with Oxone

Coumarin-3-carboxylic acid (**I.8**; 3.0 g, 0.015 mol), Oxone (0.5 eq., 2.42 g), alcohol (3.0 eq., 0.045 mol), and acetonitrile (25 ml) were placed in a Schlenk tube. The mixture was stirred at 80°C for 18-48 h. The reaction mixture was subsequently diluted with ethyl acetate and washed with a 5% sodium bicarbonate solution and water. The organic layer was dried using anhydrous Na_2_SO_4_, subsequently filtered, and concentrated under reduced pressure. Excess alcohol was distilled under reduced pressure. The pure coumarins (**II.2**, **II.4**, **II.7**, **II.15**, **II.18**) were obtained by crystallization from ethanol at 4°C or from a mixture of hexane/DCM at room temperature.

#### 3-Chloropropyl 2-oxo-2H-chromene-3-carboxylate (**II.2**)

White solid, M.p. 90-93 °C, yield 72% after 18 h, ^1^H NMR (500 MHz, CDCl_3_) δ 8.57 (s, 1H), 7.74 – 7.62 (m, 2H), 7.44 – 7.35 (m, 2H), 4.54 (t, *J* = 6.0 Hz, 2H), 3.78 (t, *J* = 6.3 Hz, 2H), 2.32 – 2.24 (m, 2H). ^13^C NMR (126 MHz, CDCl_3_) δ 163.2, 156.6, 155.2, 149.0, 134.5, 129.6, 124.9, 118.0, 117.8, 116.8, 62.5, 41.2, 31.4. Elemental Anal. calcd., found for C_13_H_11_ClO_4_: C (58.55, 58.47), H (4.16, 4.14).

### 2.3 General protocol for the synthesis of coumarin terpene esters **II.16** and **II.19**

The mixture of coumarin-3-carboxylic acid (1.0 g, 5.26 mmol) in dry dichloromethane (DCM, 15 ml) was treated with *N,N*′-dicyclohexylcarbodiimide (DCC, 1.7 equivalents, 8.94 mmol), 4-dimethylaminopyridine (DMAP, 5.0 mol%, 0.26 mmol), and a terpene alcohol (menthol or citronellol; 2.0 equivalents, 10.25 mmol). The reaction mixture was stirred at ambient temperature for 12 hours. The resultant by-product DCU (*N,N’*-dicyclohexylurea) precipitate was removed from the reaction mixture via filtration, and the filtrate was further concentrated. Excess menthol was eliminated using sublimation, while excess of citronellol was removed via distillation. The resultant coumarin esters were purified with column chromatography (hexane/ethyl acetate 15:1) and/or recrystallization using ethanol.

#### 3,7-dimethyloct-6-en-1-yl 2-oxo-2H-chromene-3-carboxylate (**II.16**)

Colourless oil, yield 82%, ^1^H NMR (500 MHz, CDCl_3_) δ 8.53 (s, 1H), 7.72-7.59 (m, 2H), 7.37 (ddd, *J* = 9.0, 8.4, 4.7 Hz, 2H), 5.18 – 5.08 (m, 1H), 4.47 – 4.35 (m, 2H), 2.03 (qd, *J* = 14.4, 7.3 Hz, 2H), 1.90-1.82 (m, *J* = 7.9, 2.7 Hz, 2H), 1.70 (s, 3H), 1.67 – 1.55 (m, 5H), 1.46 – 1.36 (m, 1H), 1.38-1.21 (m, 1H), 0.99 (d, *J* = 5.0 Hz, 3H). ^13^C NMR (126 MHz, CDCl_3_) δ 163.0, 156.6, 155.1, 148.4, 134.3, 131.3, 129.5, 124.8, 124.5, 118.3, 117.8, 116.7, 64.5, 36.9, 35.3, 29.5, 25.7, 25.3, 19.4, 17.6. Elemental Anal. (calcd., found for C_20_H_24_O_4_): C (73.15, 73.17), H (7.37, 7.30).

### 2.4 The synthesis of allyl-substituted coumarins

To obtain allyl derivatives of coumarins, it was necessary to synthesize the corresponding malonic acid ester **I.14.** Subsequently, the diallyl ester of malonic acid was subjected to a condensation reaction with the appropriate salicylic aldehydes (1.0 g). The reactions were carried out in acetonitrile (20 mL) in the presence of L-proline (10.0 mol%) at 80°C for 18 h. The solvent volume was halved, and pure coumarins were obtained using crystallization at 4°C from ethanol or acetonitrile, and/or by precipitation with diethyl ether.

#### Allyl 6,8-dibromo-2-oxo-2H-chromene-3-carboxylate (**I.5**)

Brick solid, mp 154-155 °C, yield 54%, ^1^H NMR (500 MHz, CDCl_3_) δ 8.43 (s, 1H), 8.01 (d, *J* = 2.21 Hz, 1H), 7.72 (d, *J* = 2.2 Hz, 1H), 6.07-6.00 (m, 1H), 5.50 (ddd, J = 17.3, 3.1, 1.6 Hz, 1H), 5.36 (ddd, *J* = 10.4, 2.5, 1.2 Hz, 1H), 4.87 (dt, *J* = 5.7, 1.5 Hz, 2H), ^13^CNMR (126 MHz, CDCl_3_) δ 162.5, 162.0, 157.9, 154.8, 147.0, 139.2, 131.2, 130.8, 120.0, 119.3. Elemental Anal. calcd., found for C_13_H_8_Br_2_O_4_: C (40.24, 40.24), H (2.08, 2.09).

### 2.5 Synthesis of allyl 2-(diphenylphosphoryl)acetate (**I.12**)

500 mg of 2-(diphenylphosphoryl)acetic acid (1.92 mmol), 2.0 ml of allyl alcohol, and Oxone (0.2 equiv., 118 mg) were placed in a Schlenk flask. The mixture was heated at 60°C for 12 hours. After this time, the alcohol was evaporated and the product was crystallized in a hexane/DCM mixture.

White solid, yield 88%, ^1^H NMR (500 MHz, CDCl_3_) δ 7.85-7.81 (m, 4H), 7.60-7.50 (m, 6H), 5.72-5.66 (m, 1H), 5.21-5.14 (m, 2H), 4.49-4.47 (m, 2H), 3.56 (d, *J* = 14.8 Hz, 2H); ^13^C NMR (126 MHz, CDCl_3_) δ 165.8 (d, *J* = 5.4 Hz), 132.9, 131.2 (d, *J* = 3.6 Hz), 131.1 (d, *J* = 9.1 Hz), 128.7, 128.6, 118.7, 66.1, 39.2 (d, *J* = 60.0 Hz). ^31^P NMR (202 MHz, CDCl_3_) δ 26.56. Anal. Calcd for C_17_H_17_O_3_P; C 68.00; H 5.71; found C 68.01; H 5.70.

Detailed synthetic procedures for the remaining compounds and spectroscopic data are provided in the Supplementary Information.

### 2.6 ADME prediction

Computational ADME (absorption, distribution, metabolism and excretion) profiling was performed using SwissADME (http://www.swissadme.ch; accessed September 25, 2025) [15]. Calculated physicochemical descriptors and drug-likeness parameters are presented in Table S1; predicted gastrointestinal absorption, blood–brain barrier penetration, skin permeation, P-glycoprotein substrate status and cytochrome P450 inhibition are presented in Table S2 (Supplementary Information). These predictions were used for preliminary compound characterization, not as direct measures of toxicity, microbial permeability or local wound exposure.

### 2.7 Molecular docking studies

Docking calculations were performed in Molecular Operating Environment (MOE) (version 2022.02; Chemical Computing Group, Montreal, QC, Canada) using a two-stage workflow (pose placement followed by refinement). The docking protocols were evaluated by redocking of the co-crystallized ligand and cross-validation using additional available ligands. These procedures assessed computational performance rather than biological target engagement. Based on the validation, the following settings were selected for production runs: ligand placement scored with London dG (GBVI/WSA dG for RhlR), followed by refinement and rescoring with AlphaHB. Detailed validation metrics and docking outputs (top-ranked poses) are provided in the Supplementary Information (Tables S3–S6 and Figures S1–S2).

### 2.8. Biological evaluation

#### 2.8.1. Assessment of *in vitro* antimicrobial activity of tested compounds towards planktonic forms of microorganisms using 96-well microplate dilution assay

The antimicrobial activity of the tested compounds was evaluated against planktonic cultures of *Staphylococcus aureus* ATCC 33591, *Pseudomonas aeruginosa* ATCC 27853, and *Candida albicans* ATCC 10231 using a 96-well microplate dilution assay combined with TTC-based metabolic activity measurement. Bacterial strains were cultured in Mueller–Hinton broth, whereas *C. albicans* was cultured in Sabouraud dextrose broth (Pol-Aura, Morąg, Poland). Overnight cultures were adjusted to the required inoculum density and diluted in the corresponding fresh medium before being added to the wells. Stock solutions of the tested compounds were prepared in DMSO (Chempur, Piekary Śląskie, Poland) and subsequently diluted in culture medium to obtain the final test concentrations. The compounds were tested in a serial concentration range from 1 mg/mL to 62.5 µg/mL. Microbial suspensions exposed to the same final concentration of solvent without the tested compound served as untreated growth controls, while medium-only wells were used as sterility and background controls. Menthol was included in the assay as a reference natural compound with known antimicrobial properties. After incubation at 37°C for 24 h, microbial metabolic activity was assessed using 2,3,5-triphenyltetrazolium chloride (TTC, Chempur, Piekary Śląskie, Poland). TTC solution was added to each well and the plates were further incubated to allow metabolically active cells to reduce colorless TTC to red formazan. After incubation the formed formazan was extracted using methanol. The obtained solutions were gently mixed to ensure complete solubilization of the formazan product. Absorbance was measured at 490 nm using a microplate reader (Byonoy, Hamburg, Germany). The metabolic activity of treated cultures was calculated relative to the untreated control, which was set as 100%. The antimicrobial effect was expressed as the percentage reduction in metabolic activity according to the following formula: Reduction of metabolic activity (%) = [1 − (A490 treated sample / A490 untreated control)] × 100. A positive reduction value indicates a lower TTC signal than that of the control; a negative value indicates an increased signal. The TTC readout reflects metabolic activity and does not independently establish changes in viable cell number, MIC or bactericidal/fungicidal activity.

#### 2.8.2. Assessment of *in vitro* antibiofilm activity of selected compounds using 96-well microplate assay

The antibiofilm activity of selected compounds was evaluated against 24 h biofilms of *S. aureus* ATCC 33591, *P. aeruginosa* ATCC 27853, and *C. albicans* ATCC 10231 using a 96-well microplate-based metabolic activity assay. Bacterial strains were cultured in Mueller–Hinton broth, whereas *C. albicans* was cultured in Sabouraud dextrose broth. Overnight cultures were adjusted to the required inoculum density, diluted in the corresponding fresh medium, and transferred into the wells of sterile 96-well microplates. The plates were incubated at 37°C for 24 h under static conditions to allow biofilm formation. After incubation, the culture medium containing non-adherent cells was carefully removed from each well. The biofilms were then gently washed once with sterile NaCl solution to remove loosely attached cells and residual medium, taking care not to disrupt the biofilm structure. After washing, the NaCl solution was carefully removed, and fresh culture medium containing the selected compounds was added to the wells. The compounds were tested in a serial concentration range from 1 mg/mL to 31.25 µg/mL. Untreated biofilms incubated in medium with the corresponding solvent concentration served as positive biofilm controls, while medium-only wells were used as sterility and background controls. Menthol was included as a reference compound. Following exposure, biofilm metabolic activity was assessed using 2,3,5-triphenyltetrazolium chloride (TTC). TTC solution was added to each well, and the plates were incubated to allow metabolically active biofilm-forming cells to reduce colorless TTC to red formazan. After incubation, the formed formazan was extracted using methanol. The obtained solutions were gently mixed to ensure complete solubilization of the formazan product. Absorbance was measured at 490 nm using a microplate reader. The metabolic activity of treated biofilms was calculated relative to untreated biofilm controls, which were set as 100%. The antibiofilm effect was expressed as the percentage reduction in biofilm metabolic activity according to the following formula: Reduction of biofilm metabolic activity (%) = [1 − (A490 treated biofilm / A490 untreated biofilm control)] × 100. A decrease in absorbance was interpreted as a reduction in the metabolic activity of biofilm-embedded cells after compound exposure.

#### 2.8.3. Qualitative visualization of treated biofilms using fluorescence microscopy and Live/Dead staining

The effect of selected compounds on biofilm viability and structure was additionally visualized using fluorescence microscopy combined with Live/Dead staining. The analysis was performed for biofilms of tested pathogens after exposure to menthol, compound **I.6**, or compound **II.20** at the selected test concentrations. Biofilms were formed under static conditions for 24 h in sterile 24-well microplates, as described above. After incubation, the culture medium containing non-adherent cells was carefully removed, and the biofilms were gently washed once with sterile NaCl solution to remove loosely attached cells and residual medium without disrupting the attached biofilm layer. Subsequently, the biofilms were exposed to the selected compounds at the tested concentrations. Untreated biofilms served as positive biofilm controls. After compound exposure, the medium was carefully removed and the biofilms were gently washed with sterile NaCl solution. Biofilm-forming cells were then stained using a Live/Dead (Filmtracer™ LIVE/DEAD™ Biofilm Viability Kit, Thermo Fisher Scientific, Waltham, MA, USA) fluorescence staining system according to the manufacturer’s instructions. The staining solution was added directly to the wells and the plates were incubated in the dark to allow fluorescent dyes to penetrate the biofilm. After staining, excess dye was carefully removed, and the biofilms were gently rinsed with sterile NaCl solution. Fluorescence microscopy was performed using a LumaScope 620 (Etaluma, Carlsbad, CA, USA) microscope at 20× magnification. Images were acquired from representative fields of view for untreated control biofilms and biofilms treated with menthol, **I.6**, or **II.20**. Green fluorescence was interpreted as staining of predominantly membrane-intact cells, and orange/red fluorescence as staining associated with compromised membrane integrity. Changes in staining patterns and biofilm coverage were assessed qualitatively.

#### 2.8.4. Fibroblast cytotoxicity *in vitro* testing

The cytotoxicity of selected compounds was evaluated *in vitro* using L929 murine fibroblasts (ATCC CCL-1) according to the general principles of ISO 10993-5 for the biological evaluation of medical materials and compounds. The assay was performed to determine whether the tested substances affected fibroblast viability under the applied experimental conditions. Fibroblasts were cultured in DMEM (Biowest, Riverside, MO, USA) supplemented with 10% fetal bovine serum (Biowest, Riverside, MO, USA) and 1% penicillin–streptomycin under standard conditions at 37°C in a humidified atmosphere containing 5% CO. Cells were seeded into sterile 96-well plates at a density of 1 × 10 cells/well in 100 µL of complete culture medium and incubated for 24 h to allow cell attachment and formation of a subconfluent monolayer. Subsequently, the culture medium was removed and replaced with fresh medium containing the tested compounds. Menthol, compound I.6, and compound II.20 were tested at a final concentration of 1 mg/mL. Untreated fibroblasts maintained in culture medium served as the negative control, while fibroblasts exposed to 25% ethanol served as the cytotoxicity-positive control. If applicable, a vehicle control containing the highest concentration of solvent used for compound preparation was included. After 24 h of exposure, cell viability was assessed using the Neutral Red Uptake assay. Briefly, the treatment medium was removed, and Neutral Red solution was added to each well at a final concentration of 50 µg/mL. The plates were incubated for 3 h under standard cell culture conditions to allow viable cells to incorporate the dye. After incubation, the Neutral Red solution was removed, and the cells were gently washed with PBS to eliminate unincorporated dye. The accumulated dye was then extracted using a destaining solution composed of ethanol, acetic acid, and water, and the plates were shaken until complete dye solubilization. The absorbance was measured spectrophotometrically using a microplate reader at 540 nm, with background correction at 620–690 nm. Cell viability was calculated relative to untreated control cells, which were set as 100%. The cytotoxic effect was expressed as the percentage reduction in fibroblast viability according to the following formula:

**Reduction of fibroblast viability** (%) = [1 − (Absorbance of treated sample / Absorbance of untreated control)] × 100. In accordance with the commonly applied ISO 10993-5 interpretation criterion, a reduction in cell viability exceeding 30% relative to untreated control cells was considered indicative of cytotoxicity. Therefore, samples maintaining cell viability at or above 70% of the untreated control were classified as non-cytotoxic under the applied *in vitro* conditions. In parallel, fibroblast morphology and viability were qualitatively assessed by fluorescence microscopy using Live/Dead staining. Live, membrane-intact cells were visualized as green fluorescent objects, whereas membrane-compromised or non-viable cells were visualized as orange/red fluorescent objects. This microscopic assessment was used only to support the quantitative viability data and to detect potential compound-induced changes in cell morphology.

#### 2.8.5. Galleria mellonella toxicity in vivo testing

The *in vivo* toxicity of selected compounds was evaluated using the *Galleria mellonella* larvae model. Larvae were obtained from the in-house standardized breeding colony maintained by the Platform for Unique Models Application (P.U.M.A.), Department of Translational Technologies, Wroclaw Medical University. Only healthy, actively motile larvae without signs of melanization, mechanical damage, or developmental transition were selected for the experiment. Before the experiment, larvae were randomly assigned to experimental groups. Larvae of comparable body weight were used to reduce biological variability between groups. The tested compounds, including menthol, compound **I.6**, and compound **II.20**, were prepared in the appropriate solvent and administered to larvae at the selected test concentrations. A solvent-treated group was included as a vehicle control, while untreated larvae served as a negative control. The compounds were administered by injection into the larval hemocoel using a sterile Hamilton’s microsyringe. After treatment, larvae were placed in sterile Petri dishes and incubated under controlled conditions. Larval survival and general condition were monitored daily over the observation period. Larvae were considered dead when they showed no response to mechanical stimulation. In addition to survival, visible signs of toxicity, including reduced motility, darkening/melanization, flaccidity, and altered body morphology, were recorded. The results were expressed as the percentage of surviving larvae in each experimental group over time. The *G. mellonella* assay was used as a preliminary *in vivo* biocompatibility screen to assess whether the tested compounds caused acute toxicity under the applied experimental conditions.

## 3. Results and Discussion

### 3.1 Synthesis of coumarin-based and phosphorus-containing compounds

In this work, a chemically diverse set of compounds was tested, comprising parent coumarin (**II.20**), allyl-substituted coumarins, coumarin-3-carboxylic acid and its alkyl esters, as well as phosphorus-containing derivatives (phosphine oxides and phosphonate-containing analogues). In addition, selected non-coumarin compounds used in the synthetic procedures (diallyl malonate, citronellol and menthol) were also included in the screening.

This library was assembled to probe structure-activity relationships and to examine how molecular architecture influences antimicrobial and antibiofilm activity. Several compounds included in the screening studies have been previously described in the literature, while others represent new structures (**I.5**, **I.12, II.2**, and **II.16**). **Figure 2** summarizes the structures of all compounds evaluated in this study and includes the corresponding identifiers used throughout the manuscript. The designation “this work” in **Figure 2** identifies compounds obtained using the procedures described in this study. The present screening compared previously reported and newly prepared structures against the selected wound-associated microorganisms. Therefore, the present work provides new insights into the biological potential of these coumarin- and phosphorus-containing derivatives, as well as the additional non-coumarin compounds tested.

**Figure 2.**
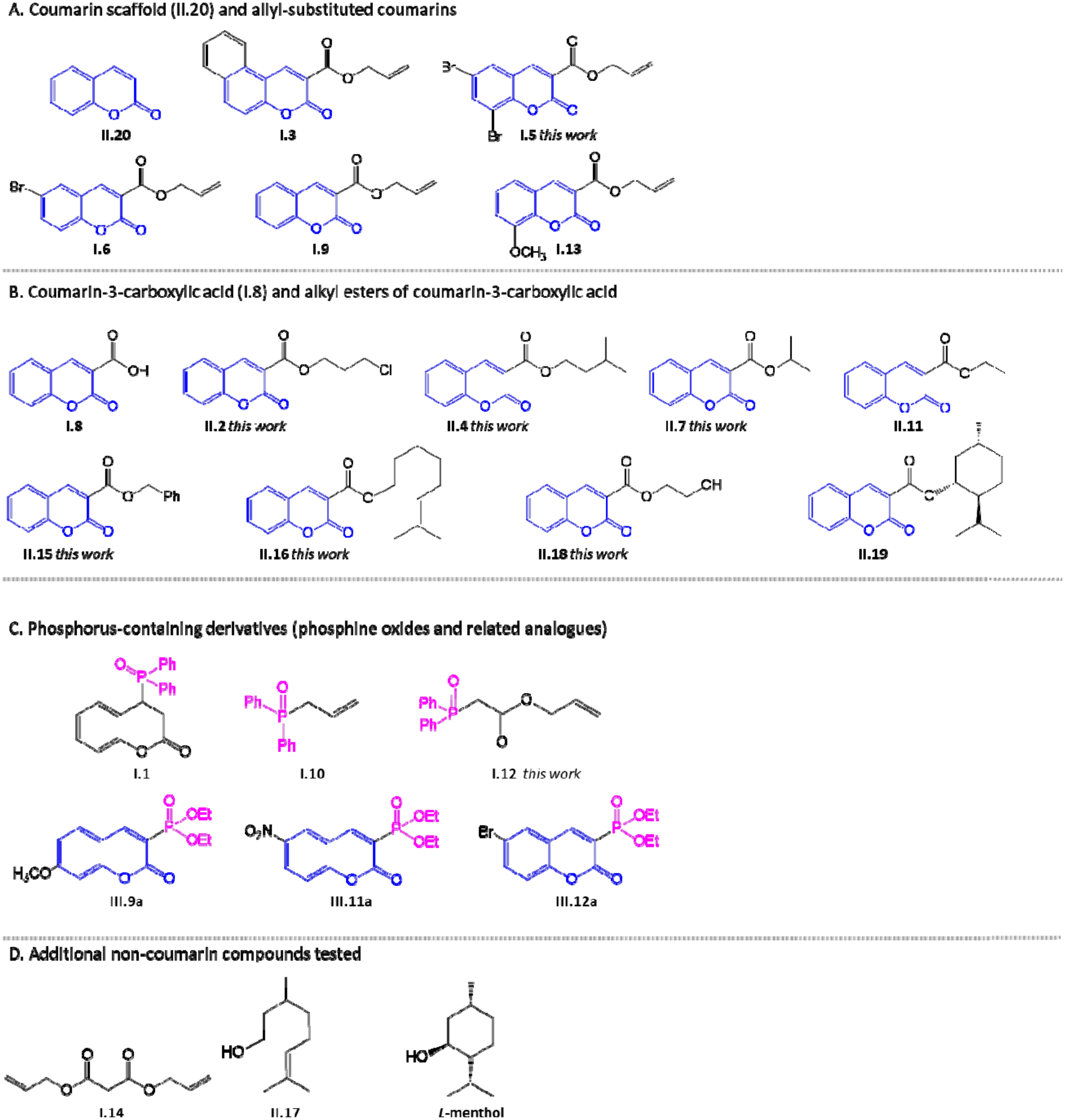
Structures of all compounds included in the antimicrobial screening, with the identifiers used throughout the manuscript. (A) Coumarin reference scaffold and related core allyl structures; (B) alkyl-substituted coumarins and coumarin-3-carboxylate derivatives; (C) organophosphorus-containing analogues (phosphine oxides and coumarin phosphonates); (D) non-coumarin comparators.

Allyl and alkyl derivatives of coumarins (**I.3, I.5, I.6, I.9, I.13, II.7, II.11, II.15**) were afforded by the Knoevenagel condensation reaction, which is one of the simplest and most effective approaches to the synthesis of 3-substituted coumarins [16]. The reaction of the corresponding malonic acid derivatives with salicylic aldehyde proceeded at 80°C for 18–48 h. L-Proline was used as a catalyst as an alternative to conventional organic amine catalysts such as piperidine or pyrrolidine. This methodology allowed the target compounds to be obtained with a yield of up to 94%.

In turn, alkyl esters of coumarin-3-carboxylic acid (**I.8**) such as: **II.2**, **II.4**, **II.7**, **II.15**, and **II.18** were afforded by esterification reaction using Oxone (2KHSO ·KHSO ·K SO) as a catalyst. The esterification conditions are described in Section 2.2. This method is simple and economical and allows a range of coumarin-3-carboxylic acid derivatives to be synthesized with very high yields (up to 94%), providing an alternative to classical esterification methods. However, in the synthesis of terpene coumarin derivatives (**II.16** and **II.19**), it was necessary to employ the standard Steglich esterification reaction, utilizing DCC (*N,N*′-dicyclohexylcarbodiimide) as a condensing agent and catalytic amounts of DMAP (4-dimethylaminopyridine). Phosphine oxide derivatives **I.1** and **I.10** were prepared according to procedures well known from the literature, developed for classical organophosphorus chemistry [17,18]. Compound I.12 was obtained via the esterification of phosphinoylacetic acids with allyl alcohol in the presence of catalytic amounts of Oxone.

Phosphonate coumarin derivatives (**III.9a, III.11a,** and **III.12a**) were prepared according to the general procedure described in the literature, consisting of the formation of coumarin-3-phosphonates in the reaction of salicylic aldehyde derivatives with phosphonoacetates [19]. We modified this procedure by employing pyrrolidine and acetic acid (0.2 equivalents each) as the catalytic system and running the reaction in acetonitrile at 80°C for 18 hours with the addition of molecular sieves. This allowed us to afford the target phosphonate coumarins in yields up to 89% (see Supplementary Information).

### 3.2. *In silico* ADME analysis

Early characterization of physicochemical and predicted pharmacokinetic properties can guide subsequent compound optimization. The calculated descriptors (Table S1) indicate that the coumarin derivatives generally exhibit drug-like properties according to conventional criteria [20]. None of the compounds was predicted to be a P-glycoprotein substrate. Among the coumarin derivatives, I.1 and II.16 were predicted to inhibit CYP3A4, while none was predicted to inhibit both CYP3A4 and CYP2D6. Several derivatives were predicted to inhibit CYP2C9, CYP2C19 or CYP1A2 (Table S2). These predictions identify potential pharmacokinetic liabilities rather than demonstrating safety. In the context of local wound treatment, descriptors such as lipophilicity and aqueous solubility are useful for preliminary compound characterization; actual local exposure and tolerability require experimental assessment.

In terms of physicochemical properties, as expected, esterification of coumarin-3-carboxylic acid **I.8** to allyl esters (**I.3, I.5**, **I.6**, **I.9**, **I.13**) and alkyl esters (**II.2**, **II.4**, **II.7**, **II.11**, **II.15**, **II.16**, **II.19**) increases lipophilicity (with the exception of the 2-hydroxyethanol ester **II.18**). This modification is accompanied by a decrease in aqueous solubility (logS). Substitutions within the phenyl ring of the coumarin scaffold (e.g., **III.11a**, **III.12a**, **I.13**, **I.6, I.5**) modulate lipophilicity in predictable ways. For instance, bromination at the position 6 of compound **I.6** slightly increases lipophilicity relative to the unsubstituted ester **I.9**, whereas second bromination at the position 8 (**I.5**) has a much more pronounced effect, also reducing predicted solubility. The highest lipophilicity values were predicted for the *L*-menthol ester **II.19** (logP = 4.25) and citronellol ester **II.16** (logP = 4.65), both of which also exhibited the lowest solubility, particularly according to the Silicos-IT algorithm. Esterification additionally increases the molar refractivity (MR), but all values remain below Ghose’s recommended threshold of 130. Compared with the parent coumarin **II.20** and coumarin-3-carboxylic acid **I.8**, esterification especially with alkyl fragments in type II compounds, increases the fraction of sp³-hybridized carbon atoms, a structural descriptor associated with aspects of medicinal chemistry optimization [21]. Among the phosphorus derivatives (**I.1**, **III.9a**, I**II.11a**, **III.12a**), compound **I.1** containing a diphenylphosphine oxide group at position 4 exhibits higher lipophilicity and poorer solubility compared with type **III** derivatives bearing diethyl phosphonate groups at position 3.

### 3.3 Evaluation of antimicrobial and antibiofilm activities

The antimicrobial screening results are summarized in **Figures 3–5** as the percentage change in metabolic activity relative to untreated controls (corresponding to 0% reduction). To provide context for the observed activity profiles, menthol - a readily available natural monoterpene with reported antimicrobial properties [22–24] was included in the screening panel as a comparative benchmark. Overall, several tested molecules produced greater reductions in metabolic activity than menthol in at least one microorganism model.

**Figure 3.**
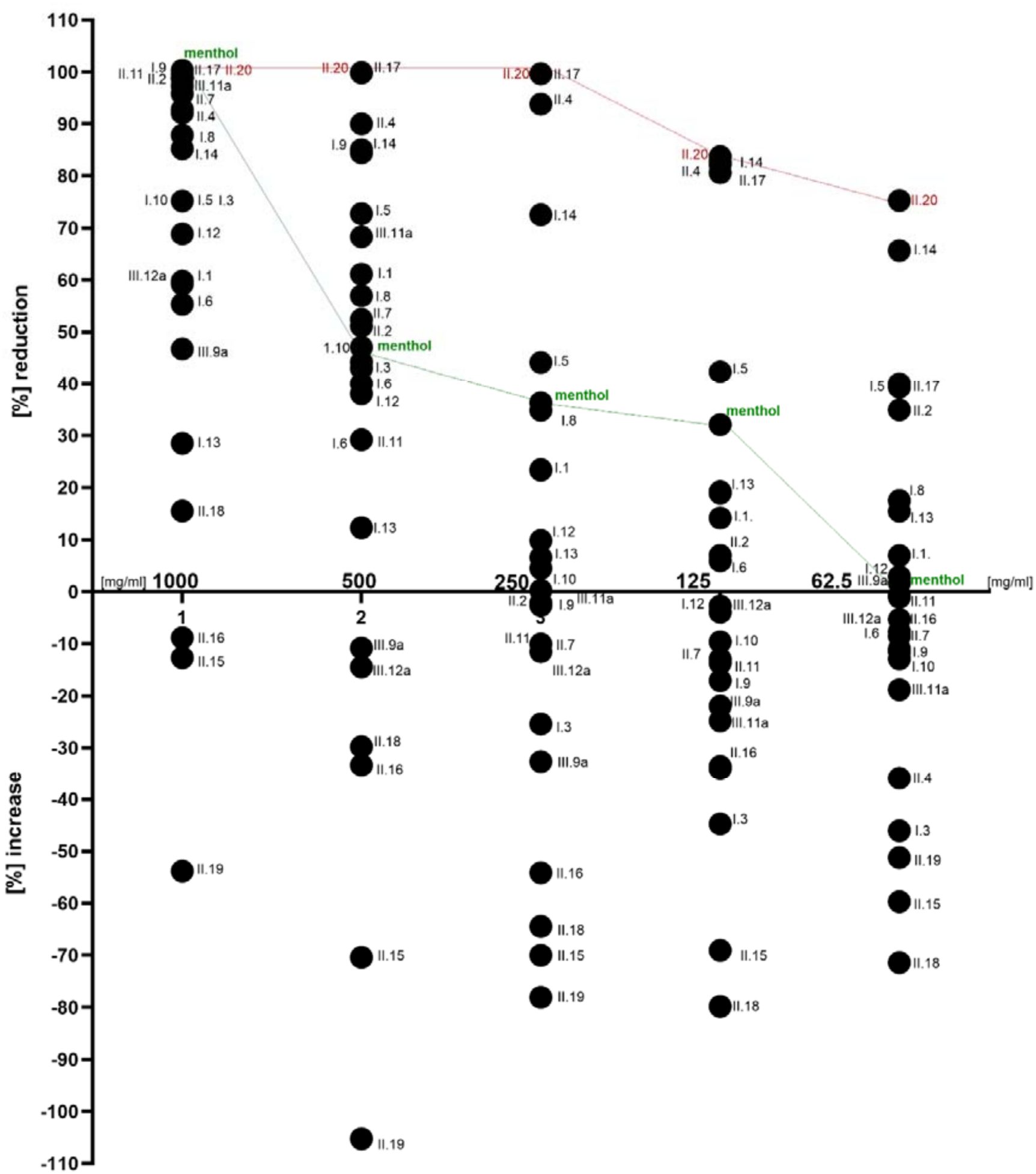
Changes in metabolic activity of *S. aureus* expressed as the percent increase or decrease relative to untreated controls. For visual guidance, menthol (a representative natural monoterpene included as a comparative benchmark) is highlighted in green, while **II.20**, parent coumarin, the most active compound in this assay, is highlighted in red. Concentration values on the x-axis are in µg/mL (1000 µg/mL = 1 mg/mL).

**Figure 4.**
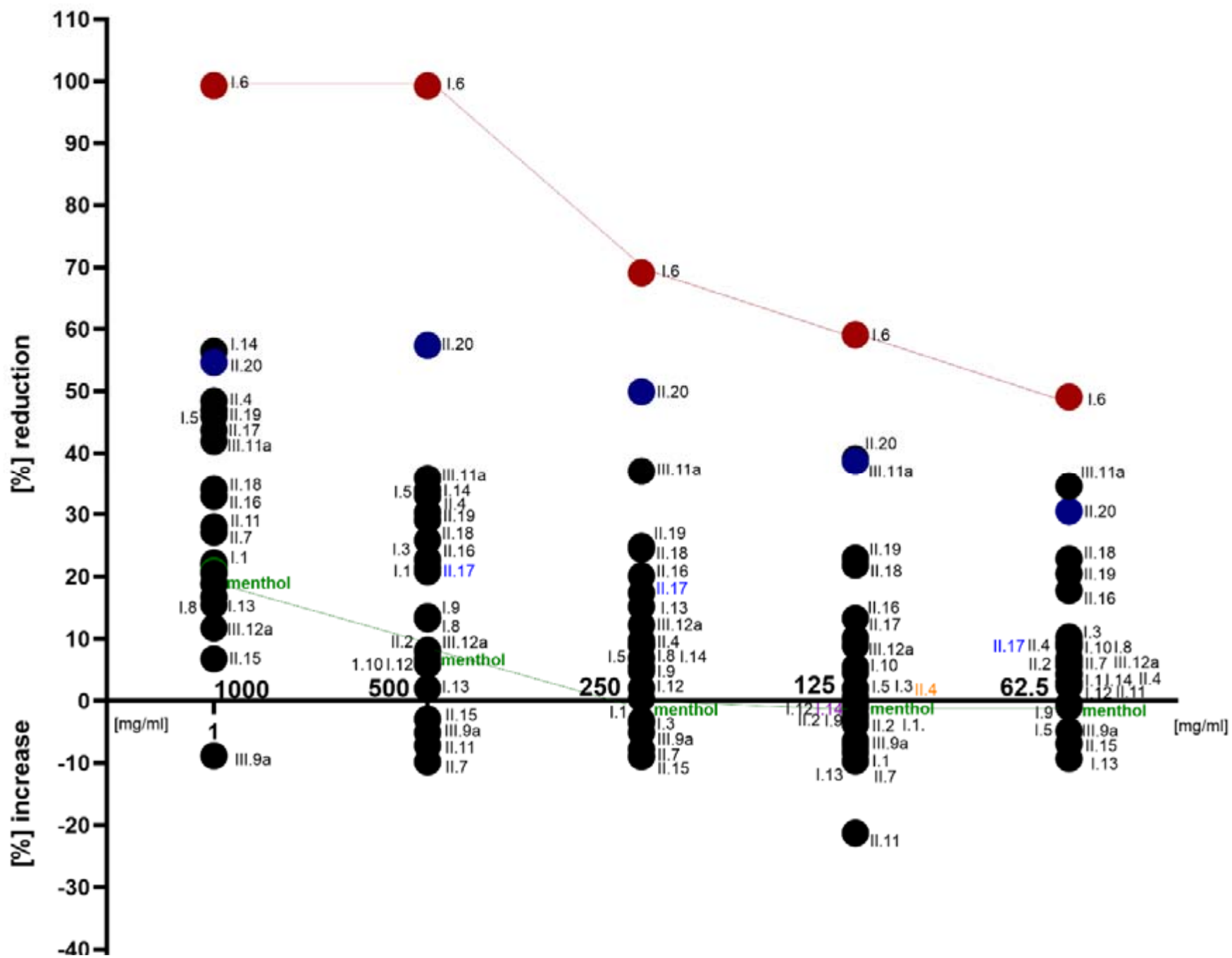
Changes in metabolic activity of *P. aeruginosa* expressed as the percent increase or decrease relative to untreated controls. For visual guidance, menthol (a representative natural monoterpene included as a comparative benchmark) is highlighted in green; **I.6**, the most active compound in this assay, is highlighted in red; and **II.20**, parent coumarin, which showed the highest activity against *S. aureus* and notable activity against *P. aeruginosa*, is highlighted in blue. Concentration values on the x-axis are in µg/mL (1000 µg/mL = 1 mg/mL).

**Figure 5.**
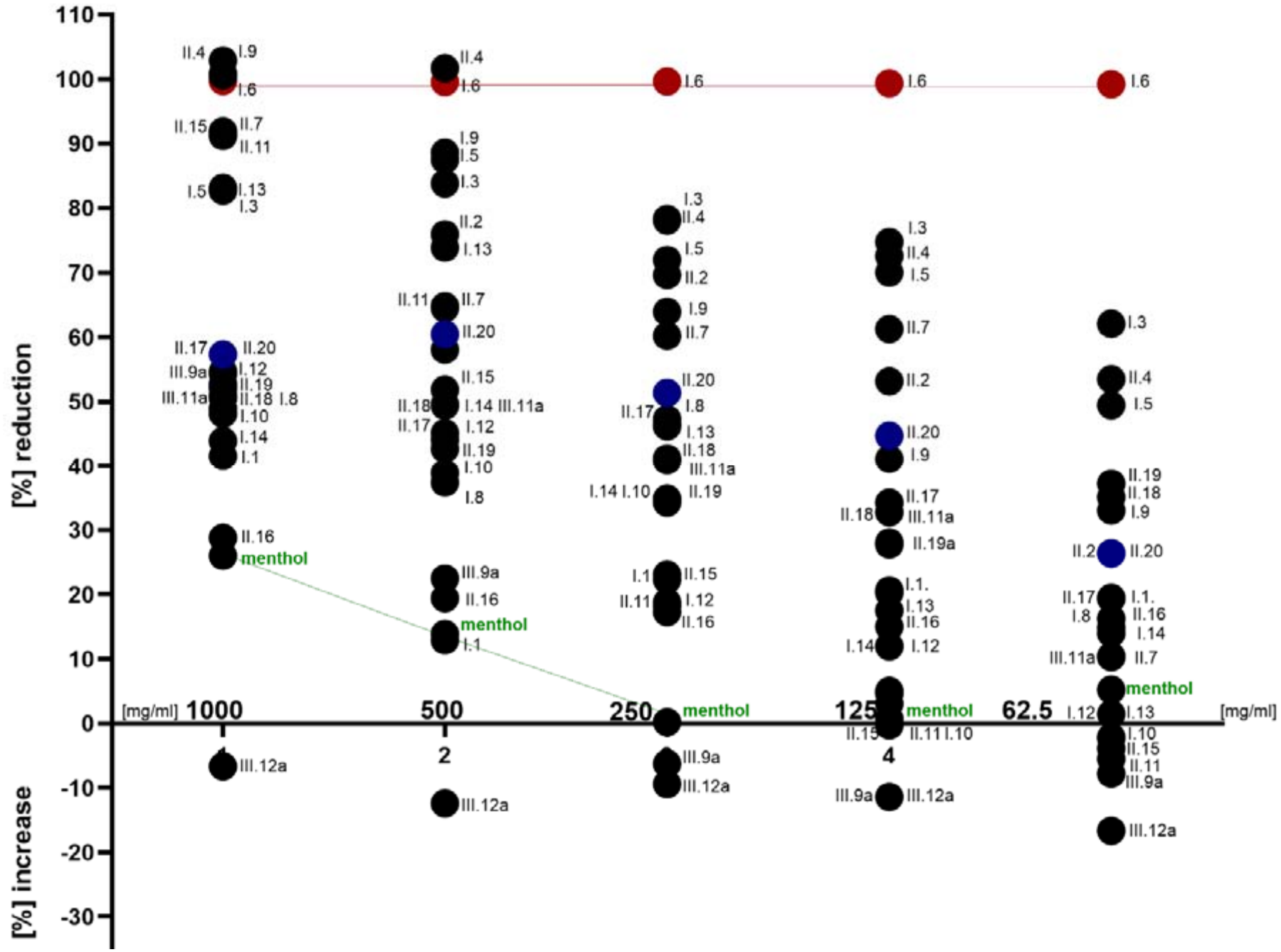
Changes in metabolic activity of *C. albicans* expressed as the percent increase or decrease relative to untreated controls. For visual guidance, menthol (a representative natural monoterpene included as a comparative benchmark) is highlighted in green; **I.6**, the most active compound in this assay, is highlighted in red; and **II.20**, parent coumarin which displayed the highest activity against *S. aureus*, is highlighted in blue. Concentration values on the x-axis are in µg/mL (1000 µg/mL = 1 mg/mL).

As shown in **Figures 3-5**, selected compounds produced greater reductions in microbial metabolic activity than menthol. Regarding *S. aureus*, the most effective compounds were predominantly **II.20** (parent coumarin), **II.17** (citronellol), and II.4 (a coumarin alkyl ester); for *P. aeruginosa*, they were **I.6, II.20**, and I.14 (diallyl malonate); and for *C. albicans*, the most active molecules were **I.6**, II.4, and I.3.

The organophosphorus derivatives (I.1, I.10, I.12, III.9a, III.11a, III.12a) generally displayed moderate-to-low activity in the planktonic screening. Differences in lipophilicity, hydrogen-bonding properties and molecular size may contribute to this pattern, although these descriptors vary across the organophosphorus series. The predicted physicochemical properties do not establish microbial uptake or membrane partitioning, and the mechanism underlying the lower activity remains unresolved.

Among the coumarin-3-carboxylate esters, **I.6** showed particularly pronounced activity against *C. albicans* and *P. aeruginosa*, whereas its activity against *S. aureus* was moderate relative to other tested compounds. Compared with the more hydrophobic terpene esters II.16 and II.19, **I.6** exhibits a predicted balance between lipophilicity and aqueous solubility. Its brominated coumarin scaffold and allyl ester substituent may contribute to the observed species-dependent activity, although neither solubility in the assay medium nor microbial uptake was directly established by the computational analysis.

Conversely, the **II.20** molecule exhibited strong antimicrobial activity against *S. aureus*, achieving a 100% reduction in metabolic activity at 1 mg/mL and substantial reduction at 62.5 µg/mL. It was also effective against *P. aeruginosa* and *C. albicans*, resulting in a reduction of approximately 60–30%, depending on the applied concentration. Additional testing of **I.6** against *C. albicans* at lower concentrations, which reached a near-complete reduction in metabolic activity at 62.5 µg/mL (**Figure 5**), revealed a dose-dependent effect: 50% reduction at 31.25 µg/mL and approximately 25% reduction at 7.81 µg/mL. As evident, particularly in **Figure 3**, exposure to specific molecules (e.g., molecules **II.16** and **II.18**) at particular concentrations resulted in a [%] increase in the metabolic activity of pathogens. This phenomenon could be attributed either to an upregulation of metabolic processes as a response to stress exposure or to an increase in cell numbers. To distinguish between these possibilities, quantitative culturing of *S. aureus* cells exposed to 1 mg/mL of **II.19** was performed. The number of viable *S. aureus* cells after exposure was 90.8 ± 4.3% relative to the untreated control, indicating no increase in recoverable viable cells under this specific condition. The increased TTC signal in this combination may therefore reflect an altered metabolic response rather than an increase in viable cell number; the underlying mechanism was not established.

Based on the planktonic screening, **I.6** and **II.20** were selected for assessment of their activity against preformed 24 h biofilms in the species–compound combinations presented in **Figure 6**.

**Figure 6.**
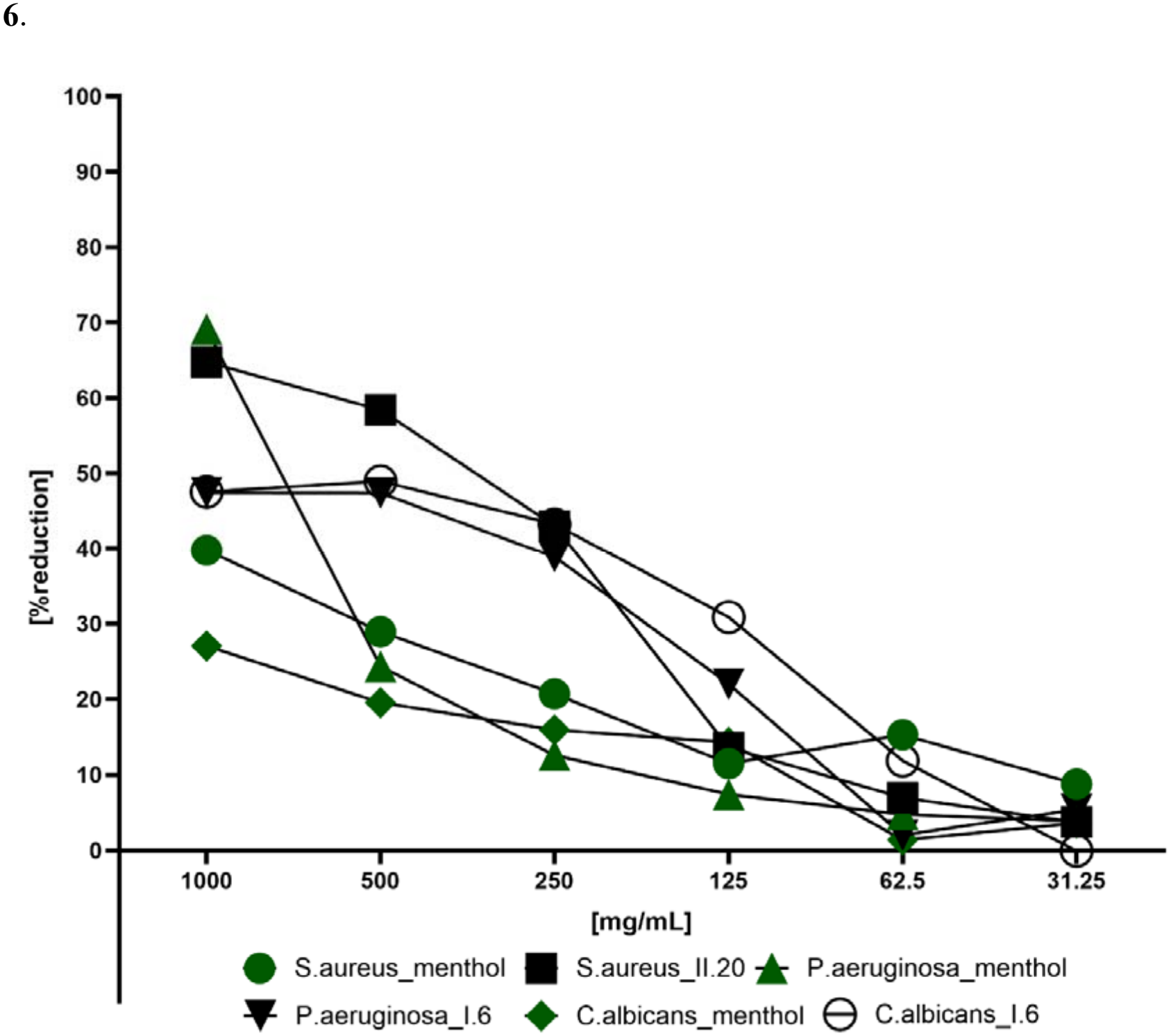
Comparison of antibiofilm activity of **II.20** and **I.6** and menthol towards *S. aureus*, *P. aeruginosa* and *C. albicans*. Concentration values on the x-axis are in µg/mL (1000 µg/mL = 1 mg/mL).

As shown in **Figure 6**, **II.20** reduced the metabolic activity of preformed *S. aureus* biofilms more effectively than menthol at several concentrations, while **I.6** showed a comparable advantage against *C. albicans* and *P. aeruginosa* at selected concentrations. The relative performance was concentration- and species-dependent; notably, menthol produced a greater reduction than **I.6** in *P. aeruginosa* biofilms at the highest tested concentration, whereas **I.6** performed better at several lower concentrations. Overall, the selected coumarins generally showed lower activity against preformed biofilms than against planktonic cells. These assays evaluated effects on established biofilms rather than inhibition of initial biofilm formation.

The metabolic assessment was complemented by qualitative fluorescence microscopy using live/dead staining.

Representative fluorescence micrographs (**Figure 7**) showed changes in green and orange/red staining patterns and biofilm coverage after treatment. These observations complemented the TTC-based assessment by providing qualitative information on membrane integrity and the distribution of biofilm-associated cells. As the two readouts reflect different biological properties, the images were not used to quantify differences in viability or to establish a molecular mechanism of action.

**Figure 7.**
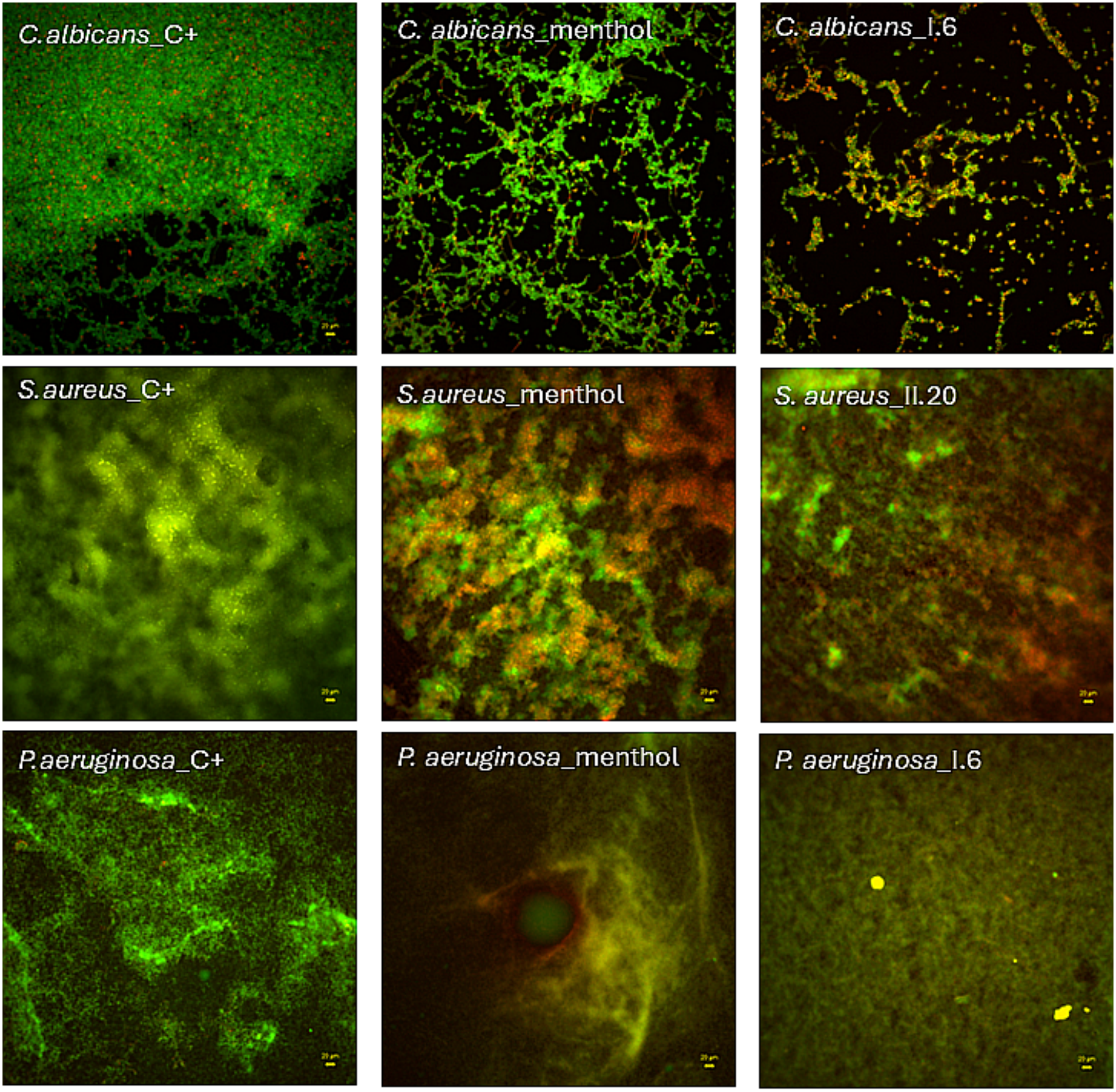
Representative fluorescence micrographs of untreated (C+) and treated biofilms of *C. albicans*, *S. aureus* and *P. aeruginosa*. Treatments comprised menthol and the indicated coumarin (**I.6** or **II.20**). LumaScope 620, 20× magnification; Live/Dead staining. Green fluorescence indicates predominantly membrane-intact cells, and orange/red fluorescence indicates compromised membrane integrity. Scale bar: 20 µm.

The selected coumarins **I.6** and **II.20** and the reference compound menthol were subsequently assessed for cytotoxicity toward L929 fibroblasts at 1 mg/mL (**Figure 8**).

**Figure 8.**
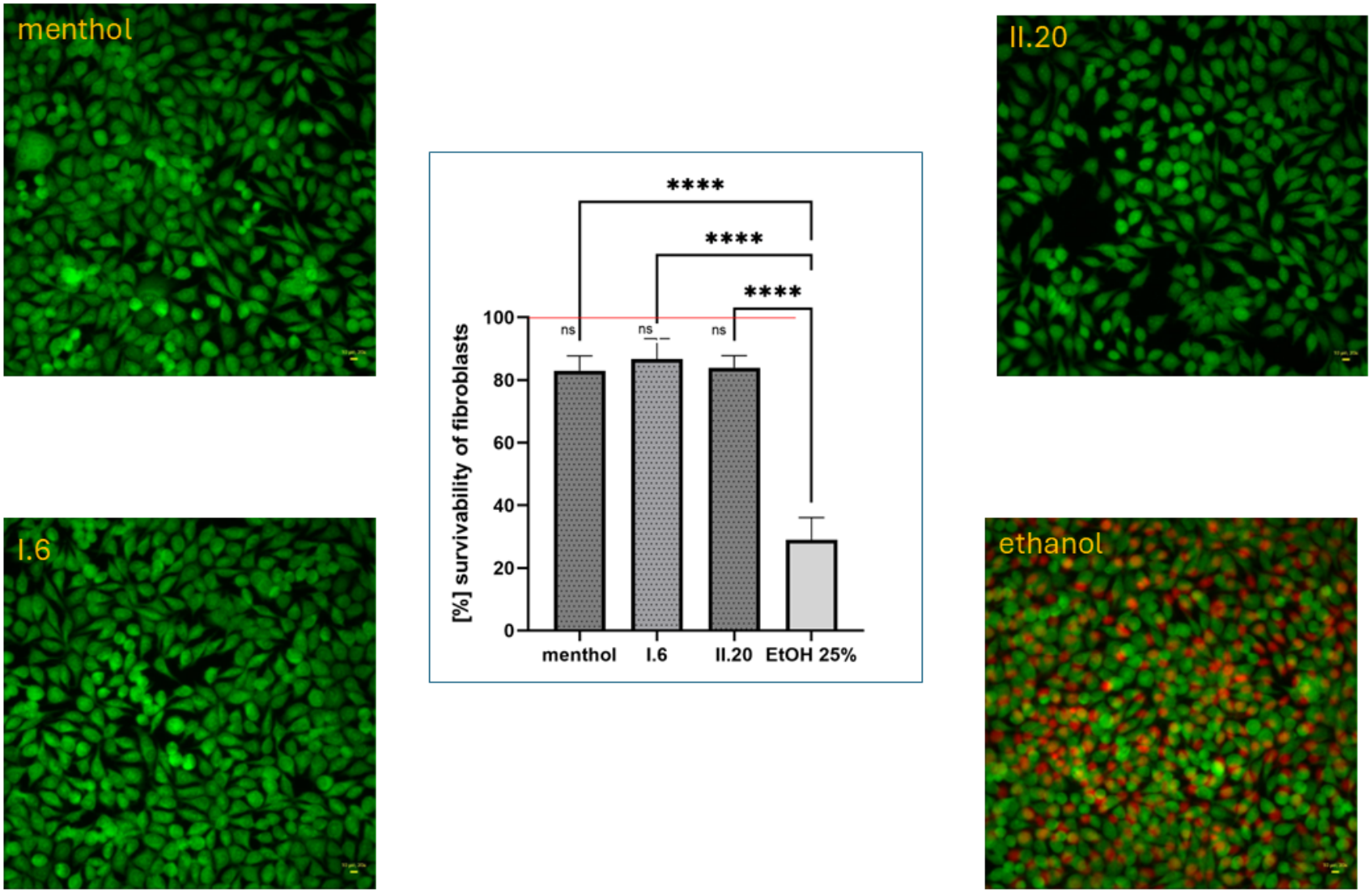
Relative viability (%) of L929 fibroblasts following exposure to the tested compounds. The red line indicates the untreated control (100% viability). Asterisks and “ns” denote the indicated statistically significant and non-significant comparisons, respectively. EtOH 25%: 25% (v/v) ethanol. Representative Live/Dead fluorescence micrographs show predominantly membrane-intact (green) and membrane-compromised (orange/red) cells. Scale bar: 20 µm.

At 1 mg/mL, the reduction in L929 fibroblast viability did not exceed 20% for any of the tested compounds (menthol, **II.20**, **I.6**), and no marked morphological changes were observed in the representative micrographs. All three compounds were therefore classified as non-cytotoxic according to the applied *in vitro* criterion. Acute tolerability was further assessed *in vivo* using *G. mellonella* larvae. Larval survival remained high in the compound-treated groups over the five-day observation period (**Figure 9**), although a decrease was observed, particularly for **I.6** at 120 h. These results provide complementary preliminary tolerability data.

**Figure 9.**
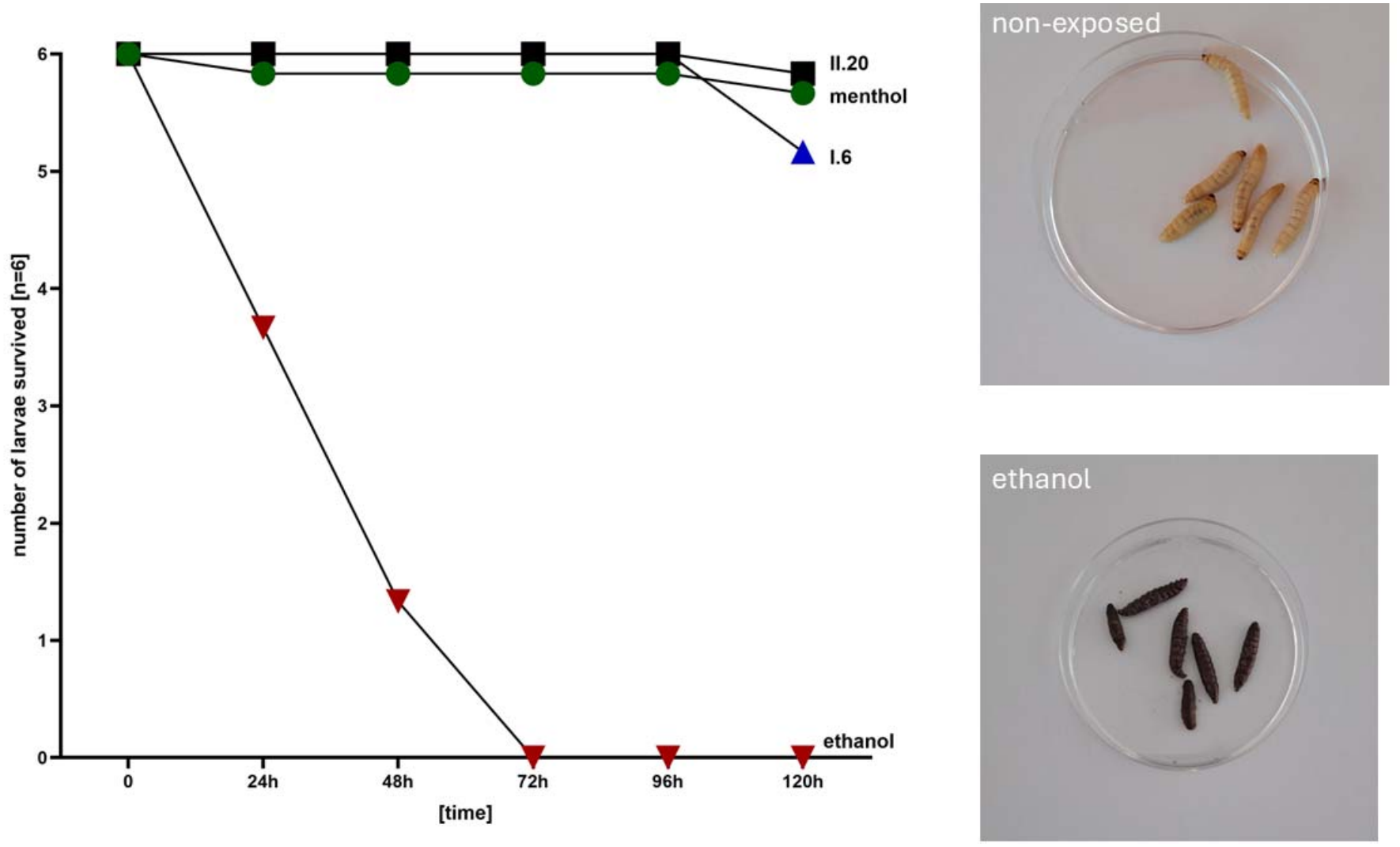
Survival of larvae exposed to menthol, **II.20**, **I.6** or ethanol. Representative untreated larvae were motile and cream-colored; ethanol-exposed larvae showed loss of motility, flaccidity and darkening.

### 3.4 Exploratory structure-based profiling of quorum-sensing receptor interactions

Qais *et al.* [25] reported antibiofilm and anti-quorum-sensing (QS) activity of coumarin against Gram-negative bacteria. Their molecular docking and molecular dynamics analyses suggested possible interactions with several proteins implicated in QS-related processes. Together with earlier literature on coumarins and bacterial QS [2], these findings provided a rationale for exploring how modification of the parent coumarin scaffold may alter predicted receptor recognition. The distinct activity profiles of **I.6** and **II.20** motivated a focused comparison of these compounds and menthol in selected bacterial receptor models.

Three QS regulators from *P. aeruginosa* were selected for exploratory docking: RhlR (PDB code: 7R3J), PqsR (PDB code: 4JVI), and LasR (PDB code: 2UV0). CviR from *Chromobacterium violaceum* (PDB code: 3QP5) was included as a comparative LuxR-type receptor model, allowing examination of ligand accommodation within structurally distinct binding pockets; it was not a model of any of the experimentally tested strains. The deposited structures represent reference receptor conformations rather than strain-specific models of *P. aeruginosa* ATCC 27853. Calculations were performed using MOE 2022.02, and the scoring results and predicted protein–ligand interactions are presented in **Table 1** and **Figure 10**. Redocking and cross-validation were performed as described in Materials and Methods. Additional docking of compounds with reported experimental activity in the ChEMBL database suggested an association between AlphaHB scores and experimental activity for LasR and PqsR (Figures S1 and S2); the data available for CviR and RhlR were insufficient to draw analogous conclusions. In the LasR and PqsR reference sets, the most active compounds yielded scores below −100. This empirical observation was used for qualitative prioritization within the applied workflow and should not be interpreted as a universal activity threshold or evidence of receptor binding.

**Figure 10.**
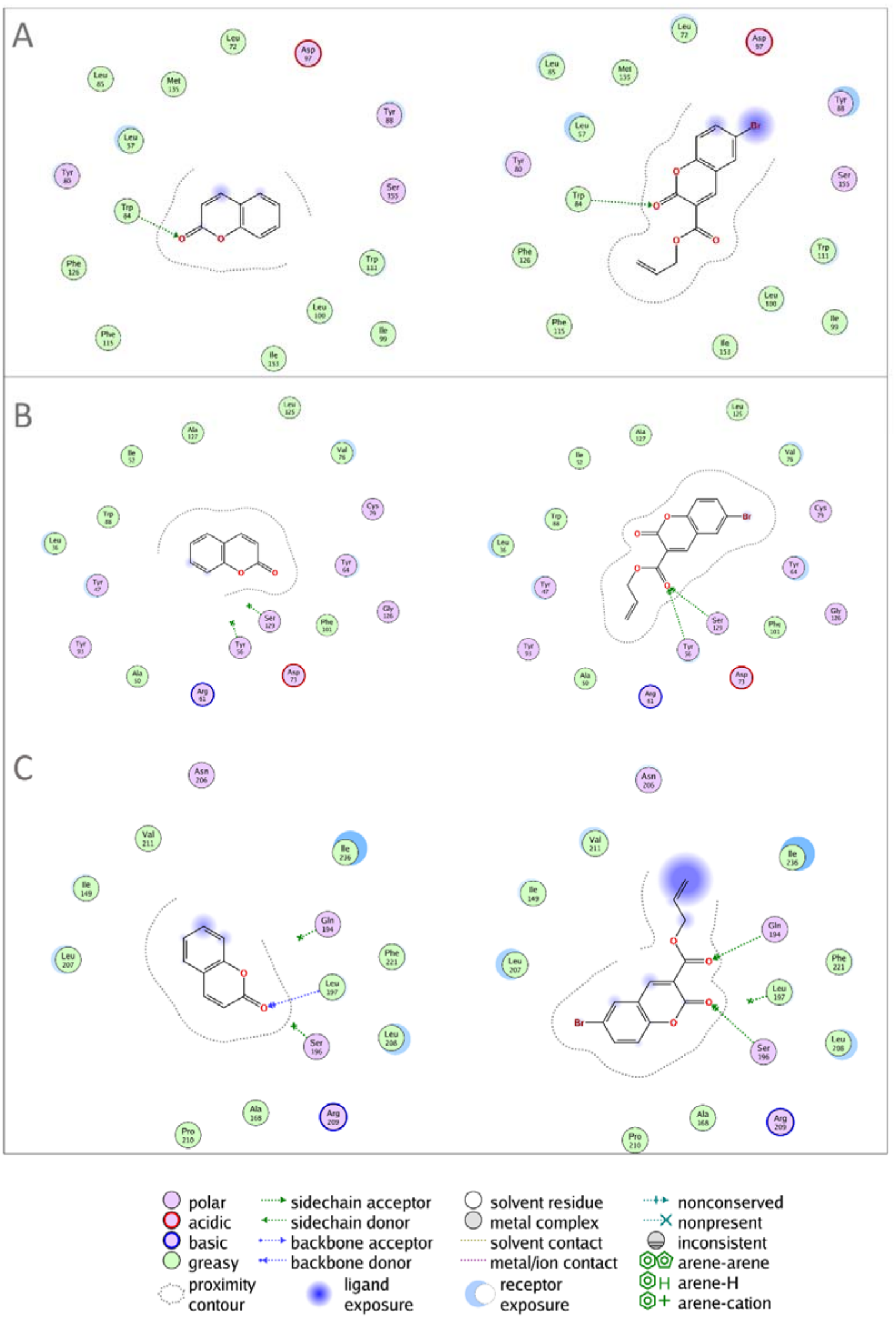
Predicted hydrogen bonds and other interactions of coumarin **II.20** (left) and compound **I.6** with the investigated proteins: (A) CviR, (B) LasR, and (C) PqsR. No specific hydrogen bond was predicted in the RhlR model.

**Table 1.**
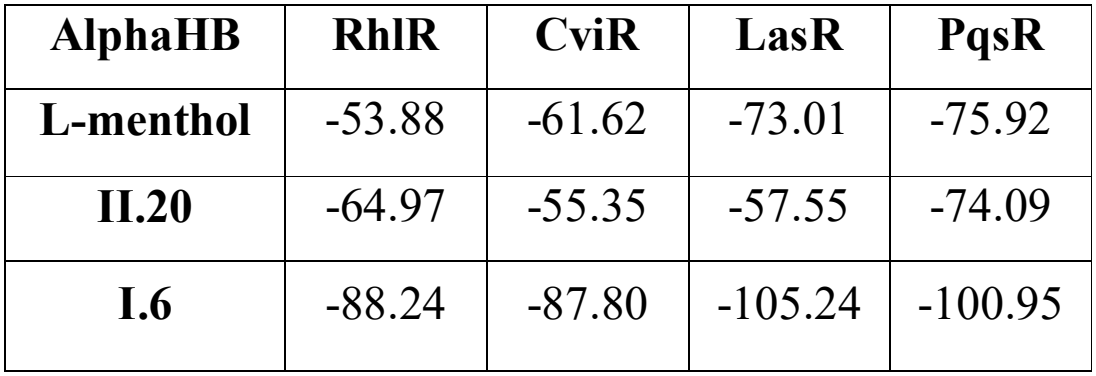
AlphaHB scoring function values for the top-ranked docking poses.

Compound **I.6** yielded more favorable AlphaHB scores than parent coumarin **II.20** and menthol in each of the four receptor models (**Table 1**). Its scores for LasR (−105.24) and PqsR (−100.95) were below the empirical reference-set threshold, supporting prioritization of these two proteins for subsequent investigation in *P. aeruginosa*. The scores are computational ranking metrics, not experimental binding affinities. Differences in ligand size and the number of potential contacts may contribute to the observed ranking, and comparisons between different receptor models should be interpreted qualitatively.

#### 3.4.1 Predicted binding modes of the QS receptors

Three of the analyzed proteins (LasR, RhlR and CviR) belong to the LuxR-type quorum sensing receptor family, which is characteristic of Gram-negative bacteria and regulates population density–dependent gene expression through binding of N-acyl homoserine lactone (AHL) autoinducers (**Figure 11**). All three receptors share a homologous two-domain architecture consisting of an *N*-terminal ligand-binding domain and a *C*-terminal DNA-binding domain. In each case, the AHL ligand binds within a deep, hydrophobic pocket of the ligand-binding domain. Conserved polar residues (e.g., tryptophan and tyrosine) interact with the polar homoserine lactone ring, while hydrophobic residues surround the acyl chain, stabilizing the ligand–receptor complex and enabling protein dimerization. Although this binding mechanism is conserved among the three receptors, the length of the acyl chain differs between natural ligands. Consequently, the shape of the native ligand is closely related to the specific architecture of the binding pocket and determines receptor selectivity toward synthetic ligands [26].

**Figure 11.**
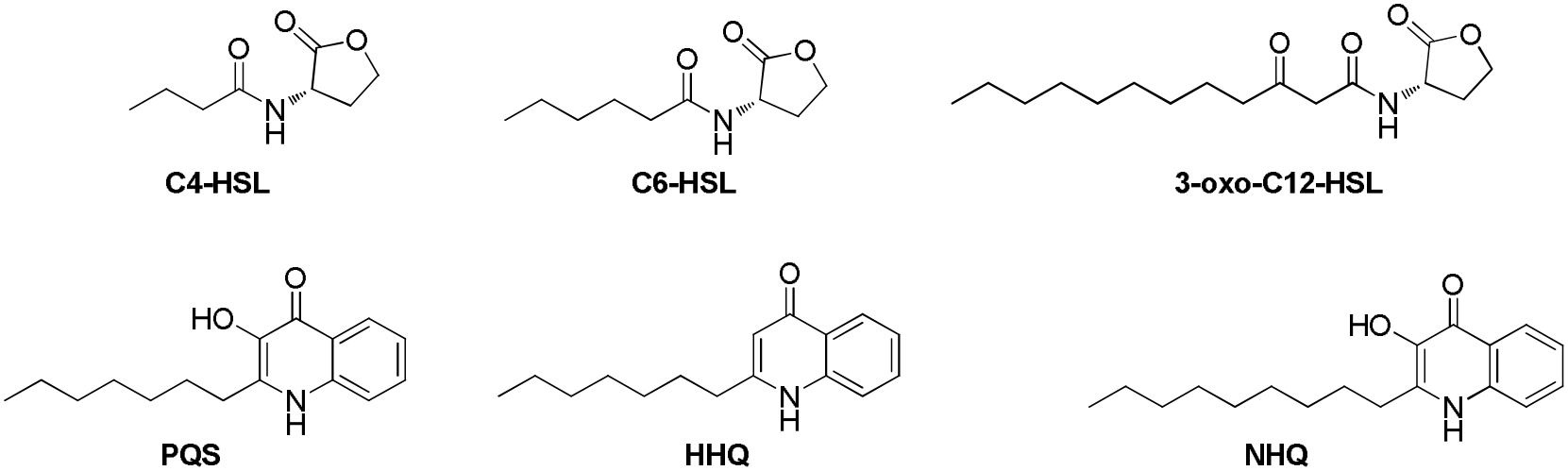
The structures of autoinducers specific for the investigated receptors: LasR – **3-oxo-C12-HSL**; RhlR – **C4-HSL**; CviR – **C6-HSL**; PqsR – PQS, **HHQ**, **NHQ**.

In all three LuxR-type receptors, compound **I.6** is predicted to adopt an inverted binding mode in which the coumarin ring occupies the region normally filled by the alkyl chain of the natural autoinducer ligand, while the allyl ester moiety of **I.6** is positioned in the region corresponding to the homoserine lactone ring, occupying part of the ligand-binding pocket (**Figures 12–14**).

**Figure 12.**
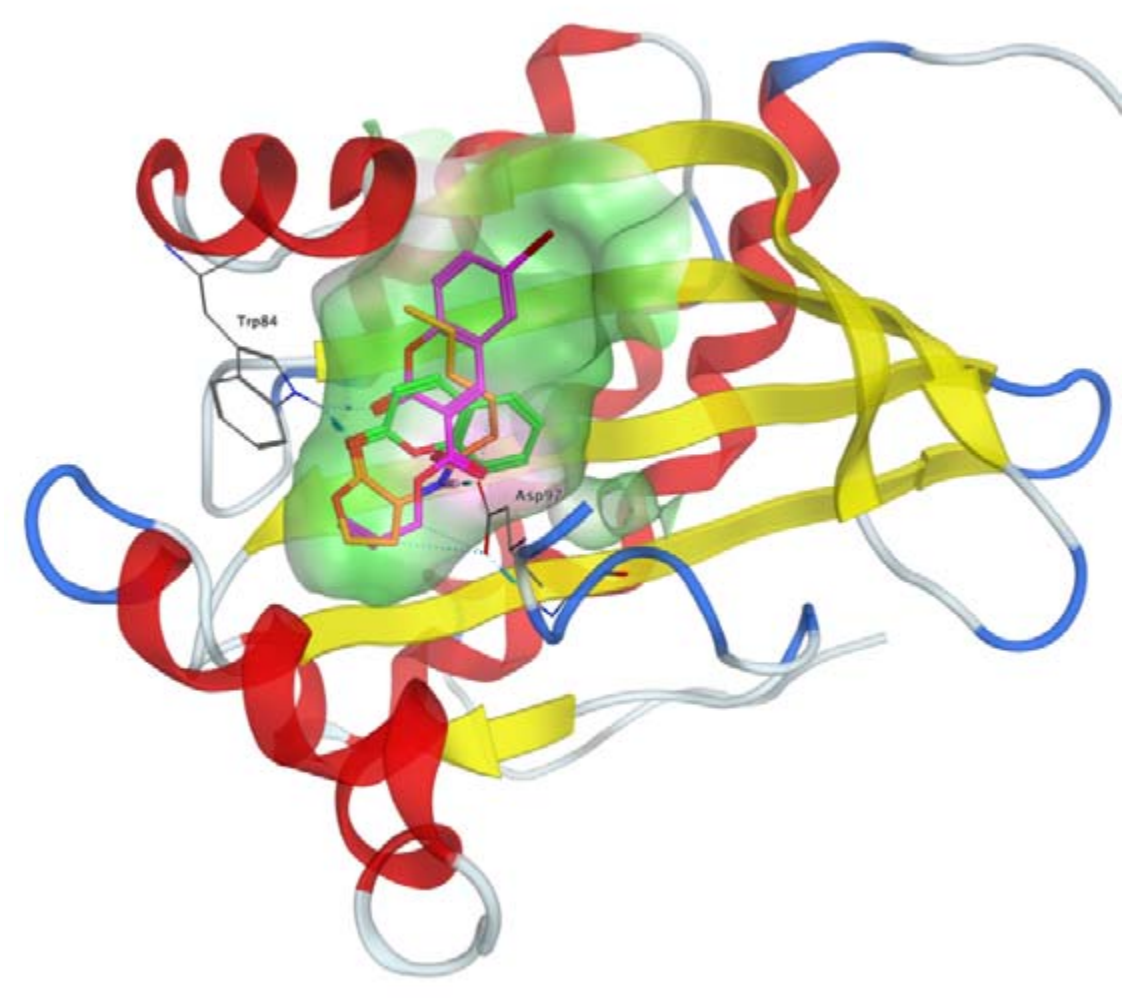
Comparison of the binding modes of compound **I.6** (magenta) and **II.20** (green) with the native ligand **C6-HSL** (orange) in the CviR binding pocket, shown on a solvent-excluded surface colored according to lipophilicity.

**Figure 13.**
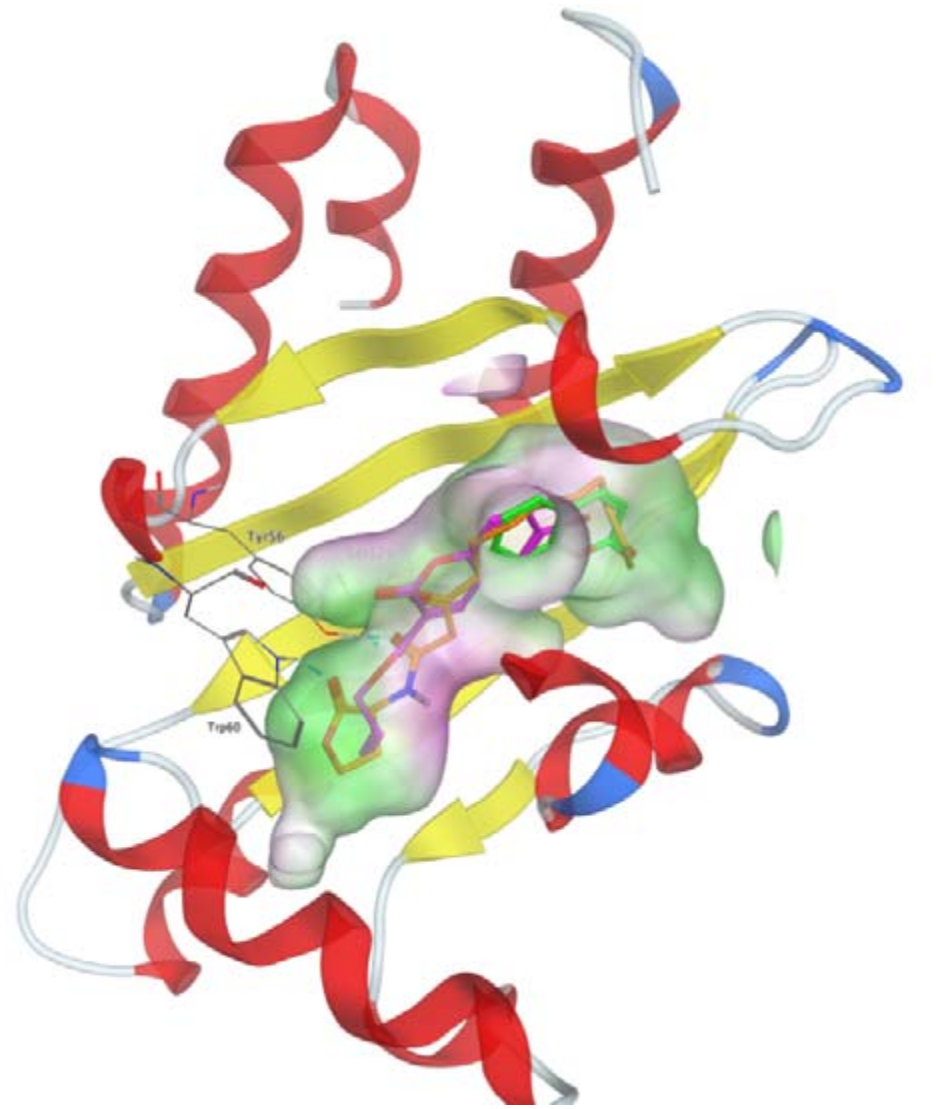
Comparison of the binding modes of compound **I.6** (magenta) and **II.20** (green) with the native ligand 3-oxo-C12-HSL (orange) in the LasR active site, shown on a solvent-excluded surface colored according to lipophilicity (green - more lipophilic, purple - more hydrophilic).

**Figure 14.**
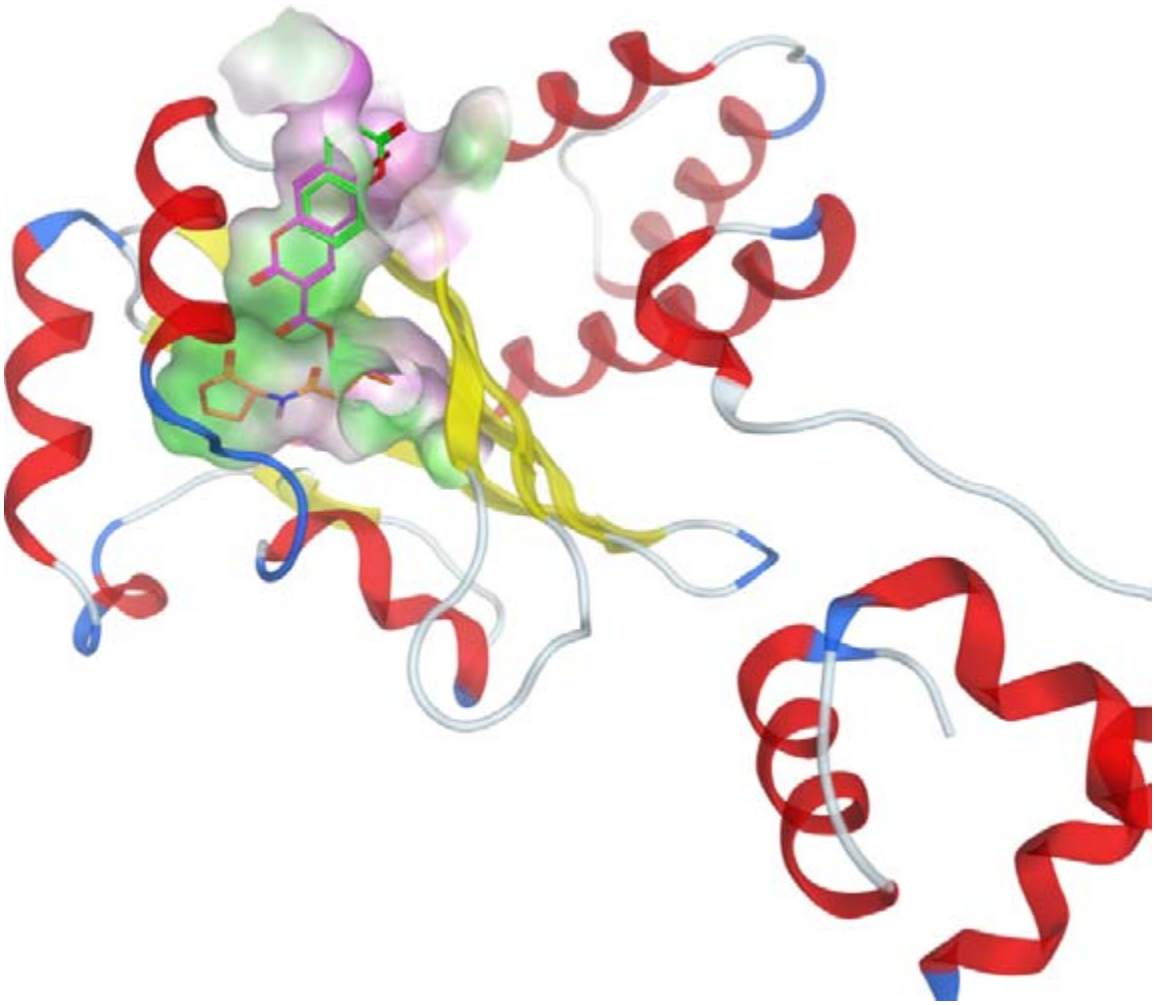
Comparison of the binding modes of compound **I.6** (magenta) and **II.20** (green) with the native ligand **C4-HSL** (orange) in the RhlR binding pocket, shown on a solvent-excluded surface colored according to lipophilicity (green - more lipophilic, purple - more hydrophilic).

In the case of CviR protein, both **I.6** and coumarin **II.20** are predicted to form a hydrogen bond with Trp84 via the carbonyl oxygen of the coumarin scaffold, analogous to the interaction formed by the lactone carbonyl group of the **C6-HSL** ligand (**Figure 12**).

In the LasR model, the top-ranked pose of **I.6** predicts hydrogen bonds with Tyr56 and Ser129 via an oxygen atom of the external ester group rather than the carbonyl oxygen of the coumarin ring (**Figure 10B**). These contacts differ from the predicted Trp84 interaction in the CviR model; their relative strengths were not experimentally established. In addition, the bromine atom occupies a hydrophobic subpocket of the binding site. The predicted pose of coumarin **II.20** lies deeper within the LasR pocket and shows predominantly hydrophobic contacts (**Figure 13**).

In the RhlR model, the smaller binding pocket appears less accommodating to the coumarin scaffold. The top-ranked poses of **I.6** and **II.20** are located near the pocket entrance, without predicted specific hydrogen bonds (**Figure 14**).

The PqsR receptor is activated by natural alkyl quinolones, primarily 2-heptyl-3-hydroxy-4(1H)-quinolone (**PQS**), as well as related alkyl quinolones 2-heptyl-4-hydroxyquinoline (**HHQ**) and 2-nonyl-4-hydroxyquinoline (NHQ), which bind within the hydrophobic active site of PqsR (**Figure 11**). In contrast to RhlR, CviR, and LasR, the predicted poses of the investigated compounds displayed additional hydrogen-bond contacts in the PqsR binding pocket relative to the natural ligand poses used for comparison.

In the PqsR model, the top-ranked pose of **I.6** predicts two hydrogen bonds: one between the coumarin carbonyl group and Ser196 and another between the allyl ester moiety and Gln194. The rigid coumarin scaffold is positioned within the hydrophobic cavity, approximately in the plane of the natural ligand HHQ, while the bromine atom occupies a deeper region of the pocket (**Figure 15**). In contrast, the predicted pose of the smaller, unsubstituted coumarin **II.20** shows a direct hydrogen bond with Leu197 (**Figure 10C**), a residue involved in a water-mediated contact in the natural ligand comparison (**Figure 15**).

**Figure 15.**
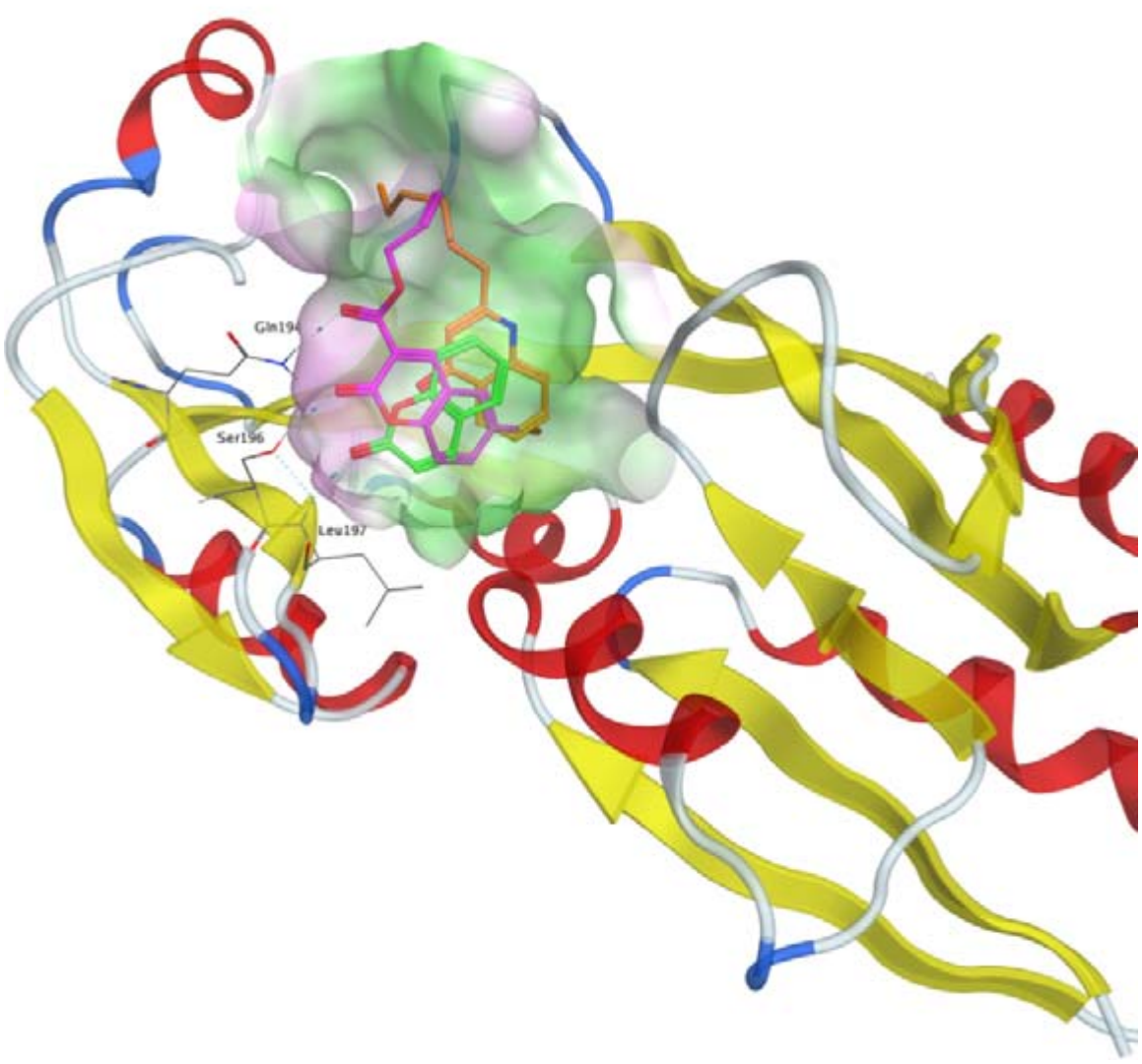
Comparison of the binding modes of compound **I.6** (magenta) and **II.20** (green) with the native ligand **HHQ** (orange) in the PqsR active site, shown on a solvent-excluded surface colored according to lipophilicity (green - more lipophilic, purple - more hydrophilic).

Collectively, these models suggest that modification of the coumarin scaffold can alter predicted recognition by bacterial QS receptors. The results prioritize LasR and PqsR for future mechanistic studies in *P. aeruginosa*, but do not establish binding, agonism, antagonism, or functional QS modulation. In particular, the effects on preformed biofilms cannot be attributed to QS interference independently of direct antimicrobial effects on the basis of the present assays. The mechanisms underlying the activity against *S. aureus* and *C. albicans* remain outside the scope of this receptor-based analysis.

## Conclusions

The results of this study indicate that antimicrobial activity within the tested compound library was not determined by the coumarin scaffold alone, but by the way this scaffold was structurally modified. Parent coumarin **II.20** showed high activity, particularly against *S. aureus*, demonstrating activity of the unmodified coumarin core in the applied screening assay. However, the activity profile of **I.6** suggests that appropriate substitution of this scaffold may shift the spectrum toward *P. aeruginosa* and *C. albicans*, rather than uniformly enhance activity across species.

The distinctive activity of **I.6** may reflect a favorable balance of structural and physicochemical features - in contrast to more hydrophobic terpene esters and more polar organophosphorus derivatives, **I.6** combines moderate lipophilicity, predicted aqueous solubility, a brominated fused benzene ring, and a flexible allyl ester moiety. This combination may facilitate both diffusion in the aqueous test environment and interaction with microbial envelopes or biofilm-associated targets. Complementary docking highlighted structure-dependent differences in predicted receptor recognition and prioritized LasR and PqsR for subsequent experimental target validation in *P. aeruginosa*. Together, the biological and computational results support further development of **I.6** and **II.20** as candidate structures, while the molecular mechanisms underlying their species-dependent activity remain to be established.

The biological studies (microbiological analyses, cell cultures, *G. mellonella in vivo* model) were supported by the Wroclaw Medical University (grant no. SUBZ.D300.26.018) and were performed within the framework of the Pharmaceutical Excellence Initiative 0701 – Non-Healing Wounds (PEI 0701), Wroclaw Medical University, Poland.

## References

[1] A. Zhao, J. Sun, Y. Liu, Understanding bacterial biofilms: From definition to treatment strategies, Front. Cell. Infect. Microbiol. (2023) 1137947. 10.3389/fcimb.2023.1137947.

[2] F.J. Reen, J.A. Gutiérrez-Barranquero, M.L. Parages, F. O’Gara, Coumarin: a novel player in microbial quorum sensing and biofilm formation inhibition, Appl. Microbiol. Biotechnol. 102(5) (2018) 2063–2073. 10.1007/s00253-018-8787-x.

[3] G.E. Ahmed, Z.A. Elshahid, E.R. El-Sawy, et al., Synthesis, biofilm formation inhibitory, and inflammation inhibitory activities of new coumarin derivatives, Sci. Rep. 14 (2024) 9106. 10.1038/s41598-024-59072-w.

[4] Y.M.S. Jamil, F. Al-Azab, A. Alhakimi, N.A.A. Al-Selwi, G.M.S. Qasem, T. Alorini, A new organophosphorus Schiff base–titanium(IV) complex: Synthesis, structural insights (XRD/Docking), and antibacterial activity, ACS Omega (2025) 48080–48090. 10.1021/acsomega.5c04204.

[5] M. Voráčová, M. Zore, J. Yli-Kauhaluoma, P. Kiuru, Harvesting phosphorus-containing moieties for their antibacterial effects, Bioorg. Med. Chem. 96 (2023) 117512. 10.1016/j.bmc.2023.117512.

[6] A. Masyita, R. Mustika Sari, A. Dwi Astuti, B. Yasir, N. Rahma Rumata, T.B. Emran, F. Nainu, J. Simal-Gandara, Terpenes and terpenoids as main bioactive compounds of essential oils, their roles in human health and potential application as natural food preservatives, Food Chem. X 13 (2022) 100217. 10.1016/j.fochx.2022.100217.

[7] F. Annunziata, C. Pinna, S. Dallavalle, L. Tamborini, A. Pinto, An overview of coumarin as a versatile and readily accessible scaffold with broad-ranging biological activities, Int. J. Mol. Sci. 21 (2020) 4618.

[8] F. Belluti, G. Fontana, L. Bo, N. Carenini, C. Giommarelli, F. Zunino, Design, synthesis and anticancer activities of stilbene-coumarin hybrid compounds: identification of novel proapoptotic agents, Bioorg. Med. Chem. 18(10) (2010) 3543–3550. 10.1016/j.bmc.2010.03.069.

[9] Z. Ngaini, M.A. Jefferi, S. Farooq, Synthesis, molecular docking, ADMET studies and antimicrobial activities of coumarin-chalcone hybrid derivatives, Nat. Prod. Res. (2024) 1–10. 10.1080/14786419.2024.2422524.

[10] P. Finkbeiner, J.-P. Hehn, C. Gnamm, Phosphine oxides from a medicinal chemist’s perspective: Physicochemical and in vitro parameters relevant for drug discovery, J. Med. Chem. 63(13) (2020) 7081–7107. 10.1021/acs.jmedchem.0c00407.

[11] D. Hendlin, E.O. Stapley, M. Jackson, et al., Phosphonomycin, a new antibiotic produced by strains of Streptomyces, Science 166 (1969) 122–123. 10.1126/science.166.3901.122.

[12] X.-C. Yang, C.-M. Zeng, S.R. Avula, X.-M. Peng, R.-X. Geng, C.-H. Zhou, Novel coumarin aminophosphonates as potential multitargeting antibacterial agents against Staphylococcus aureus, Eur. J. Med. Chem. 245 (2023) 114891. 10.1016/j.ejmech.2022.114891.

[13] B. Litim, Z. Cheraiet, S. Meliani, A. Djahoudi, A. Boukhari, Synthesis and potent antimicrobial activity of novel coumarylthiazole α-aminophosphonate derivatives, Mol. Divers. 26 (2022) 1161–1174. 10.1007/s11030-021-10242-2.

[14] N.A. Mahizan, S.K. Yang, C.L. Moo, A.A.-L. Song, C.M. Chong, C.W. Chong, A. Abushelaibi, S.E. Lim, K.S. Lai, Terpene derivatives as potential agents against antimicrobial resistance (AMR) pathogens, Molecules 24(14) (2019) 2631. 10.3390/molecules24142631.

[15] A. Daina, O. Michielin, V. Zoete, SwissADME: a free web tool to evaluate pharmacokinetics, drug-likeness and medicinal chemistry friendliness of small molecules, Sci. Rep. 7 (2017) 42717. 10.1038/srep42717.

[16] M.M. Zeydi, S.J. Kalantarian, Z. Kazeminejad, Overview on developed synthesis procedures of coumarin heterocycles, J. Iran. Chem. Soc. 17 (2020) 3031–3094. 10.1007/s13738-020-01984-1.

[17] K. Szwaczko, P. Strzyga-Łach, M. Struga, E. Kiernozek-Kalińska, K. Szafrański, A. Skiba, A. Płazińska, K. Skalicka-Woźniak, A. Bielenica, Design, Synthesis, Structure– Activity Relationships, and Preliminary Anticancer Properties of Menthol-Modified Coumarin Esters and 3,4-Dihydrocoumarin Derivatives, ACS Omega 10(40) (2025) 46418–46434. 10.1021/acsomega.5c01784.

[18] S. Kimura, N. Saito, A stereocontrolled total synthesis of (±)-saframycin A, Tetrahedron 74(34) (2018) 4504–4514. 10.1016/j.tet.2018.07.017.

[19] A. Bojilova, R. Nikolova, C. Ivanov, N.A. Rodios, A. Terzis, C.P. Raptopoulou, A comparative study of the interaction of salicylaldehydes with phosphonoacetates under Knoevenagel reaction conditions: Synthesis of 1,2-benzoxaphosphorines and their dimers, Tetrahedron 52(38) (1996) 12597–12612. 10.1016/0040-4020(96)00748-X

[20] S. Pathania, P.K. Singh, Analyzing FDA-approved drugs for compliance of pharmacokinetic principles: should there be a critical screening parameter in drug designing protocols?, Expert Opin. Drug Metab. Toxicol. 17(4) (2021) 351–354. 10.1080/17425255.2021.1865309.

[21] F. Lovering, J. Bikker, C. Humblet, Escape from Flatland: Increasing saturation as an approach to improving clinical success, J. Med. Chem. 52(21) (2009) 6752–6756. 10.1021/jm901241e.

[22] D. Trombetta, F. Castelli, M.G. Sarpietro, et al., Mechanisms of antibacterial action of three monoterpenes, Antimicrob. Agents Chemother. 49(6) (2005) 2474–2478. 10.1128/AAC.49.6.2474-2478.2005.

[23] Y. Li, F. Zhou, Y. Wen, K. Liu, L. Chen, Y. Mao, S. Yang, T. Yi, (−)-Menthol-Based thixotropic hydrogel and its application as a universal antibacterial carrier, Soft Matter 10 (2014) 3077–3085. 10.1039/C3SM52999A.

[24] D. Szulczyk, M. Woziński, M. Koliński, et al., Menthol- and thymol-based ciprofloxacin derivatives against Mycobacterium tuberculosis: in vitro activity, lipophilicity, and computational studies, Sci. Rep. 13 (2023) 16328. 10.1038/s41598-023-43708-4

[25] F.A. Qais, M.S. Khan, I. Ahmad, F.M. Husain, R.A. Khan, I. Hassan, S.A. Shahzad, W. AlHarbi, Coumarin exhibits broad-spectrum antibiofilm and antiquorum sensing activity against Gram-negative bacteria: In vitro and in silico investigation, ACS Omega 6(29) (2021) 18823–18835. 10.1021/acsomega.1c02046

[26] L.A. Hawver, S.A. Jung, W.-L. Ng, Specificity and complexity in bacterial quorum-sensing systems, FEMS Microbiol. Rev. 40(5) (2016) 738–752. 10.1093/femsre/fuw014

