## Supplemental Figures and Tables for "Coumarin-based antimicrobial candidates: Structural diversification and integrated *in silico*, *in vitro* and *in vivo* evaluation"

*Correspondence: adam.junka@umw.edu.pl

Abstract

Non-healing wound infections are frequently sustained by such microorganisms as *Staphylococcus aureus*, *Pseudomonas aeruginosa*, and *Candida albicans*. In this study, a structurally diverse library of synthesized and commercially available coumarin-based and organophosphorus compounds and non-coumarin comparators was evaluated for antimicrobial activity against these clinically relevant pathogens. The tested panel included allyl-substituted coumarins, alkyl esters of coumarin-3-carboxylic acid, phosphine oxide derivatives, coumarin phosphonates, and selected non-coumarin comparators, with menthol used as a reference natural compound. Several coumarin-based compounds produced greater reductions in microbial metabolic activity than menthol, with compound II.20 (parent coumarin) being the most effective against *S. aureus*, while compound I.6 (allyl-substituted coumarin) displayed the most pronounced activity against *P. aeruginosa* and *C. albicans*. The organophosphorus derivatives generally showed moderate or limited antimicrobial effects under the tested conditions, potentially reflecting differences in polarity and membrane partitioning. Some compounds increased the TTC-based metabolic signal; for the examined compound-strain combination, this increase was not accompanied by an increase in viable cell counts. The two most promising compounds, **I.6** and **II.20** (parent coumarin), were subsequently evaluated against preformed biofilms. Both reduced biofilm metabolic activity, outperforming menthol in selected species–concentration combinations, although their effects were weaker than those observed against planktonic cells. Live/dead fluorescence microscopy complemented the metabolic assessment. Preliminary safety assessment showed no cytotoxicity according to the applied L929 fibroblast viability criterion at 1 mg/mL and high larval survival in the *in vivo* *Galleria mellonella* model over the observation period. *In silico* ADME profiling indicated generally drug-like physicochemical properties for the coumarin derivatives, while exploratory molecular docking yielded more favorable scores for **I.6** than for **II.20** or menthol in selected bacterial quorum-sensing receptor models, prioritizing LasR and PqsR for subsequent mechanistic studies in *P. aeruginosa*. Overall, the results identify I.6 and II.20 as promising lead structures for further development of antibiofilm agents targeting wound-associated bacterial and fungal pathogens.

**Table of Contents**

| **1. Chemistry experimental procedures and characterization** | S1 |
| --- | --- |
| 1.1 Synthesis of coumarin-3-carboxylic acid and coumarin alkyl esters | S1 |
| 1.2 General protocol for the production of coumarin terpene esters **II.16** and **II.19** | S1 |
| 1.3 The synthesis of allyl-substituted coumarins | S2 |
| 1.4 Synthesis of phosphonate coumarins | S4 |
| 1.5 Synthesis of phosphine oxide derivative | S4 |
| **2. Physicochemical properties and in silico ADME/PK prediction** | S6 |
| **Table S1.** Table S1. Computed physicochemical properties | S6 |
| **Table S2.** *In silico* prediction of pharmacokinetic properties | S7 |
| **3. Molecular docking (validation and additional results)** | S9 |
| **Table S3**. Cross walidation results for LasR | S9 |
| **Table S4**. Cross walidation results for PqsR | S10 |
| **Table S5**. Cross walidation results for CviR | S10 |
| **Table S6**. Cross walidation results for RhiR | S10 |
| **Figure S1** | S11 |
| **Figure S2** | S12 |
| **4. Biological studies** |  |
| **5. NMR Spectra** |  |
| **6. References** |  |

**1. Chemistry experimental procedures and characterization**

*General*. Commercially available chemicals were obtained from Sigma-Aldrich and used as received. NMR spectra were recorded using a Bruker AV500 (^1^H 500 MHz, ^13^C NMR 126, ^31^P NMR 202 MHz) spectrometer. All spectra were obtained in CDCl_3_ solutions, and the chemical shifts (δ) were expressed in ppm using internal reference to TMS. Coupling constants (*J*) were given in Hz. The abbreviations of signal patterns were as follows: s, singlet; d, doublet; t, triplet; q, quartet; m, multiplet; b, broad. Thin-layer chromatography (TLC) was done on silica gel (Kieselgel 60, F254 on aluminum sheets, Merck) using UV light (254 nm). The elemental analyses were conducted using a PerkinElmer CHN 2400 analyzer. All column chromatographic separations and purifications were conducted using Merck silica gel 60 (230–400 mesh). Coumarin (**II.20**), *L-*menthol, and citronellol (**II.17**) used for biological assays were purchased from commercial suppliers and used without further purification.

**1.1 Synthesis of coumarin-3-carboxylic acid and coumarin alkyl esters**

The coumarin alkyl esters were obtained by reacting coumarin-3-carboxylic acid (**I.8**) with the appropriate alcohols. Coumarin-3-carboxylic acid was synthesized according to the procedure described in reference [1].

*Coumarin-3-carboxylic acid* (**I.8**)

White solid, mp 145-147 ˚C, yield 68 %, ^1^H NMR (500 MHz, DMSO-d6) δ 13.25 (s, 1H), 8.76 (s, 1H), 7.92 (dd, *J* = 7.8, 1.5 Hz, 1H), 7.77–7.71 (m, 1H), 7.45 (d, *J* = 8.4 Hz, 1H), 7.43–7.39 (m, 1H). ^13^C NMR (126 MHz, DMSO-d6) δ =  164.3, 157.1, 154.8, 148.7, 133.3, 130.0, 125.3, 118.0, 117.4, 116.3. The NMR data are consistent with those reported in the literature [1].

*General procedure for the esterification reaction with Oxone*

Coumarin-3-carboxylic acid (**I.8**; 3.0 g, 0.015 mol), Oxone (0.5 eq., 2.42 g), alcohol (3.0 eq., 0.045 mol), and acetonitrile (25 ml) were placed in a Schlenk tube. The mixture was stirred at 80°C for 18-48 h. The reaction mixture was subsequently diluted with ethyl acetate and washed with a 5% sodium bicarbonate solution and water. The organic layer was dried using anhydrous Na_2_SO_4_, subsequently filtered, and concentrated under reduced pressure. Excess alcohol was distilled under reduced pressure. The pure coumarins (**II.2**, **II.4**, **II.7**, **II.15**, **II.18**) were obtained by crystallization from ethanol at 4°C or from a mixture of hexane/DCM at room temperature.

*3-Chloropropyl 2-oxo-2H-chromene-3-carboxylate* (**II.2**)

White solid, M.p. 90-93 °C, yield 72% after 18 h, ^1^H NMR (500 MHz, CDCl_3_) δ 8.57 (s, 1H), 7.74 – 7.62 (m, 2H), 7.44 – 7.35 (m, 2H), 4.54 (t, *J* = 6.0 Hz, 2H), 3.78 (t, *J* = 6.3 Hz, 2H), 2.32 – 2.24 (m, 2H). ^13^C NMR (126 MHz, CDCl_3_) δ 163.2, 156.6, 155.2, 149.0, 134.5, 129.6, 124.9, 118.0, 117.8, 116.8, 62.5, 41.2, 31.4. Elemental Anal. calcd., found for C_13_H_11_ClO_4_: C (58.55, 58.47), H (4.16, 4.14).

*Isopentyl 2-oxo-2H-chromene-3-carboxylate* (**II.4**)

White solid, M.p. 116-118 °C yield 80 % after 48 h; ^1^H NMR (500 MHz, CDCl_3_) δ 8.50 (s, 1H), 7.65–7.60 (m, 2H), 7.40–7.30 (m, 2H), 4.41 (t, *J* = 6.8 Hz, 2H), 1.80-1.75 (m, 1H), 1.69 (q, *J* = 6.8 Hz, 2H), 1.00 (s, 3H), 0.95 (s, 3H); ^13^C NMR (126 MHz, CDCl_3_) δ 162.5, 156.2, 155.0, 149.0, 134.3, 128.1, 124.5, 119.0, 118.1, 116.0, 64.4, 37.0, 25.0, 22.2. The NMR data are consistent with those reported in the literature [2].

*Isopropyl 2-oxo-2H-chromene-3-carboxylate* (**II.7**)

White solid, M.p. 113-114 ˚C, yield 69% after 48 h; ^1^H NMR (500 MHz) δ 8.48 (s, 1H), 7.67-7.62 (m, 2H), 7.36-7.37 (m, 2H), 5.31-5.26 (m, 1H), 1.40 (d, J = 6.3, 6H); ^13^CNMR (126 MHz, CDCl_3_) δ 162.4, 158.6, 155.1, 148.2, 134.2, 129.4, 124.8, 118.7, 117.9, 116.8, 69.7, 22.8. The NMR data are consistent with those reported in the literature [3].

*Ethyl 2-oxo-2H-chromene-3-carboxylate* (**II.11**)

White solid, M.p. 95-96 °C, yield 92% after 18 h; ^1^H NMR (500 MHz, CDCl_3_) δ 8.55 (s, 1H), 7.71 – 7.61 (m, 2H), 7.44 – 7.33 (m, 2H), 4.44 (q, *J* = 7.1 Hz, 2H), 1.44 (t, *J* = 7.1 Hz, 3H). ^13^C NMR (126 MHz, CDCl_3_) δ 163.02, 156.73, 155.13, 148.62, 134.36, 129.52, 124.87, 118.26, 117.86, 116.76, 61.97, 14.24. The NMR data are consistent with those reported in the literature [4].

*Benzyl 2-oxo-2H-chromene-3-carboxylate* (**II.15**)

Brown solid, M.p. 85-89°C, yield 75% after 48 h; 1H NMR (500 MHz, CDCl_3_) δ 8.56 (s, 1H), 7.72 – 7.59 (m, 2H), 7.55 – 7.31 (m, 7H), 5.42 (s, 2H). ^13^C NMR (126 MHz, CDCl_3_) δ 162.72, 156.60, 155.15, 148.95, 135.41, 134.54, 129.66, 128.65, 128.44, 128.33, 124.92, 117.81, 117.79, 116.72, 67.41. The NMR data are consistent with those reported in the literature [1].

*2-Hydroxyethyl 2-oxo-2H-chromene-3-carboxylate* (**II.18**)

White solid, M.p. 130-133 °C, yield 53% after 18 h; ^1^H NMR (500 MHz, CDCl_3_) δ 8.59 (s, 1H), 7.72 – 7.64 (m, 2H), 7.44 – 7.37 (m, 2H), 4.54 – 4.48 (m, 2H), 3.98 (s, 2H). ^13^C NMR (126 MHz, CDCl_3_) δ 163.61, 155.19, 149.22, 134.61, 129.63, 125.03, 118.16, 117.83, 116.88, 67.47, 60.81. The NMR data are consistent with those reported in the literature [1].

**1.2 General protocol for the production of coumarin terpene esters** **II.16** and **II.19**.

The mixture of coumarin-3-carboxylic acid (1.0 g, 5.26 mmol) in dry dichloromethane (DCM, 15 ml) was treated with *N,N*′-dicyclohexylcarbodiimide (DCC, 1.7 equivalents, 8.94 mmol), 4-dimethylaminopyridine (DMAP, 5.0 mol%, 0.26 mmol), and terpen (menthol or citronellol (2.0 equivalents, 10.25 mmol). The reaction mixture was stirred at ambient temperature for 12 hours. The resultant by-product DCU (*N,N'*-dicyclohexylurea) precipitate was removed from the reaction mixture via filtration, and the filtrate was further concentrated. Excess menthol was eliminated using sublimation, while excess of citronellol was removed via distillation. The resultant coumarin esters were purified with column chromatography (hexane/ethyl acetate 15:1) and/or recrystallization using ethanol.

*3,7-dimethyloct-6-en-1-yl 2-oxo-2H-chromene-3-carboxylate* (**II.16**)

Colourless oil, yield 82%, ^1^H NMR (500 MHz, CDCl_3_) δ 8.53 (s, 1H), 7.72-7.59 (m, 2H), 7.37 (ddd, *J* = 9.0, 8.4, 4.7 Hz, 2H), 5.18 – 5.08 (m, 1H), 4.47 – 4.35 (m, 2H), 2.03 (qd, *J* = 14.4, 7.3 Hz, 2H), 1.90-1.82 (m, *J* = 7.9, 2.7 Hz, 2H), 1.70 (s, 3H), 1.67 – 1.55 (m, 5H), 1.46 – 1.36 (m, 1H), 1.38-1.21 (m, 1H), 0.99 (d, *J* = 5.0 Hz, 3H). ^13^C NMR (126 MHz, CDCl_3_) δ 163.0, 156.6, 155.1, 148.4, 134.3, 131.3, 129.5, 124.8, 124.5, 118.3, 117.8, 116.7, 64.5, 36.9, 35.3, 29.5, 25.7, 25.3, 19.4, 17.6. Elemental Anal. (calcd., found for C_20_H_24_O_4_): C (73.15, 73.17), H (7.37, 7.30).

*(1R,2S,5R)-2-isopropyl-5-methylcyclohexyl 2-oxo-2H-chromene-3-carboxylate* (**II.19**)

White solid, M.p. 144-146 °C, yield 61%; [α]^D^_20_ -58.5 (c 0.55, DCM); ^1^H NMR (500 MHz, CDCl_3_) δ 8.49 (s, 1H), 7.69-7.62 (m, 2H), 7.41-7.33 (m, 2H), 4.99 (td, *J* = 10.9, 4.4 Hz, 1H), 2.20-1.98 (m, 2H), 1.81-1.53 (m, 6H), 1.23-1.07 (m, 1H), 0.97 (d, *J* = 3.4 Hz, 3H), 0.95 (d, *J* = 3.8 Hz, 3H), 0.83 (d, *J* = 6.9 Hz, 3H). ^13^C NMR (126 MHz, CDCl_3_) δ 162.5, 156.6, 155.1, 147.9, 134.1, 129.4, 124.7, 118.7, 117.9, 116.7, 76.0, 46.9, 40.7, 34.1, 31.4, 26.1, 23.3, 22.0, 20.8, 16.2. The NMR data are consistent with those reported in the literature [5].

**1.3 The synthesis of allyl-substituted coumarins**

To obtain allyl derivatives of coumarins, it was necessary to synthesize the corresponding malonic acid ester **I.14** according to the procedure below.

Malonic acid (10.0 g, 0.096 mol), Oxone (0.2 equivalents), and 20 ml of allyl alcohol were introduced into a Schlenk tube. The reaction was heated at 80 °C for 48 hours. The reaction mixture was subsequently diluted with ethyl acetate and washed with a 5% sodium bicarbonate solution and water. The organic layer was dried using anhydrous Na_2_SO_4_, filtered, and concentrated under reduced pressure.

*Diallyl malonate* (**I.14**)

Colorless liquid, yield 60%, 1H NMR (500 MHz, CDCl_3_) δ 5.91 (ddt, *J* = 17.0, 10.9, 5.6 Hz, 1H), 5.38 (ddd, *J* = 17.0, 2.8, 1.6 Hz, 1H), 5.27 (ddd, *J* = 10.4, 2.5, 1.2 Hz, 1H), 4.69 (ddd, *J* = 5.6, 2.8, 1.2 Hz 2H), 3.47 (s, 1H). 13C NMR (126 MHz, CDCl_3_) δ 166.1, 131.5, 119.0, 66.2, 41.6. The NMR data are consistent with those reported in the literature [6].

*General procedure for the synthesis of allyl-substituted coumarins.* A salicylaldehyde derivative (1.0 g), diallyl malonate (1.0 equiv.), L-proline (10.0 mol %), and acetonitrile (20 ml) were combined in a Schlenk tube. The mixture was stirred at 80°C for 18 hours. The solvent volume was halved, and pure coumarins were obtained using crystallization at 4°C from ethanol or acetonitrile, and/or by precipitation with diethyl ether.

*Allyl 3-oxo-3H-benzo[f]chromene-2-carboxylate* (**I.3**)

Brown solid, mp. 113-115 ˚C, yield 56%, ^1^H NMR (500 MHz, CDCl_3_) δ 9.34 (s, 1H), 8.30 (d, J = 8.2 Hz, 1H), 8.11 (d, *J* = 9.1 Hz, 1H), 7.94 (d, *J* = 8.2 Hz, 1H), 7.77 (t, *J* = 8.2 Hz, 1H), 7.63 (t, *J* = 7.0 Hz, 1H), 7.45 (d, *J* = 8.8 Hz, 1H), 6.13-6.08 (m, 1H), 5.54 (ddd, *J* = 17.2, 2.8, 1.6 Hz, 1H), 5.38 (ddd, *J* = 10.4, 2.5, 1.3 Hz, 1H), 4.93 (dt, *J* = 5.6, 1.6 Hz, 2H), ^13^CNMR (126 MHz, CDCl_3_) δ 163.2, 156.7, 156.1, 144.8, 136.3, 131.6. The NMR data are consistent with those reported in the literature [7].

*Allyl 6,8-dibromo-2-oxo-2H-chromene-3-carboxylate* (**I.5**)

Brick solid, mp 154-155 ˚C, yield 54%, ^1^H NMR (500 MHz, CDCl_3_) δ 8.43 (s, 1H), 8.01 (d, *J* = 2.21 Hz, 1H), 7.72 (d, *J* = 2.2 Hz, 1H), 6.07- 6.00 (m, 1H), 5.50 (ddd, J = 17.3, 3.1, 1.6 Hz, 1H), 5.36 (ddd, *J* = 10.4, 2.5, 1.2 Hz, 1H), 4.87 (dt, *J* = 5.7, 1.5 Hz, 2H), ^13^CNMR (126 MHz, CDCl_3_) δ 162.5, 162.0, 157.9, 154.8, 147.0, 139.2, 131.2, 130.8, 120.0, 119.3. Elemental Anal. calcd., found for C_13_H_8_Br_2_O_4_: C (40.24, 40.24), H (2.08, 2.09).

*Allyl 6-bromo-2-oxo-2H-chromene-3-carboxylate* (**I.6**)

White solid, mp 154-155 ˚C, yield 72%, ^1^H NMR (500 MHz, CDCl_3_) δ 8.48 (s, 1H), 7.78-7.74 (m, 2H), 7.28 (d, *J* = 8.8 Hz, 1H), 6.09-6.01 (m, 1H), 5.51-5.45 (m, 1H), 5.36-5.34 (m, 1H), 4.88-4.86 (m, 1H), ^13^CNMR (126 MHz, CDCl_3_) δ δ 163.2, 155.9, 154.0, 147.4, 137.1, 131.6, 131.3, 119.3, 118.6, 117.4, 66.56 The NMR data are consistent with those reported in the literature [1].

*Allyl 2-oxo-2H-chromene-3-carboxylate* (**I.9**)

White solid, mp 50-52 ˚C, yield 80%, ^1^H NMR (500 MHz, CDCl_3_) δ 8.54 (s, 1 H), 7.65-7.60 (m, 2H), 7.34-7.31 (m, 2H), 6.00 (tdd, *J* = 16.4, 5.6, 1.9 Hz, 1 H), 5.47 (d, *J* = 16.0 Hz, 1H), 5.45 (d, *J* = 17.0 Hz, 1H), 4.85 (d, *J* = 5.6 Hz, 2H); ^13^CNMR (126 MHz, CDCl_3_) δ 162.6, 156.6, 155.1, 148.9, 134.5, 131.5, 129.6, 124.9, 119.0 , 117.8, 116.7, 66.3. The NMR data are consistent with those reported in the literature [2].

*Allyl 8-methoxy-2-oxo-2H-chromene-3-carboxylate* (**I.13**)

White solid, mp 95-96 ˚C, yield 70%, ^1^H NMR (500 MHz, CDCl_3_) δ 8.52 (s, 1H), 7.28-7.24 (m, 1H), 7.19-7.17 (m, 2H), 6.03-5.99 (m, 1H), 5.55 (ddd, *J* = 17.2, 2.8, 1.6 Hz, 1H), 5.32 (ddd, *J* = 10.4, 2.5, 1.2 Hz, 1H), 4.84 (dt, *J* = 5.7, 1.6 Hz, 2H), 3.97 (s, 3H), ^13^CNMR (126 MHz, CDCl_3_) δ 162.7, 156.0, 149.1, 147.0, 144.8, 131.5, 124.8, 120.6, 119.0, 118.4, 118.1, 116.0, 100.4, 66.4, 56.3. The NMR data are consistent with those reported in the literature [3].

**1.4 Synthesis of phosphonate coumarins**

Salicylaldehyde derivative (1.0 g), diethoxyphosphoryl-acetic acid ethyl ester (2.20 g, 9.81 mmol, 1.2 eq.), *L*-proline (0.18 g, 0.3 eq.), and acetonitrile (25 ml) were placed in a Schlenk tube. The mixture was stirred at 80 °C for 48 h. Subsequently, the volume of the solvent was evaporated. The residue was purified by column chromatography on silica gel (DCM/MeOH 50:1) to obtain phosphonate coumarins.

*Diethyl (7-methoxy-2-oxo-2H-chromen-3-yl)phosphonate* (**III.9a**)

Viscous oil, yield 84%, ^1^H NMR (500 MHz, CDCl_3_) δ 8.43 (dd, *J* = 17.0, 2.1 Hz, 1H), 7.47 (dd, *J* = 8.7, 1.7 Hz, 1H), 6.87 (d, *J* = 8.7 Hz, 1H), 6.79 (d, *J* = 2.1 Hz, 1H), 4.29-4.15 (m, 4H), 3.88 (s, 3H), 1.35 (td, *J* = 7.1, 2.0 Hz, 6H); ^13^C NMR (126 MHz, CDCl_3_) δ 164.93, 158.63 (d, *J* = 15.0 Hz), 157.54, 153.52 (d, *J* = 7.0 Hz), 130.55, 113.40, 112.97 (d, J = 199.0 Hz), 111.72 (d, *J* = 14.2 Hz), 100.57, 63.21 (d, *J* = 5.9 Hz), 56.01, 16.36 (d, *J* = 6.4 Hz); ^31^P NMR (202 MHz, CDCl_3_) δ 12.12. The NMR data are consistent with those reported in the literature [8].

*Diethyl (6-nitro-2-oxo-2H-chromen-3-yl)phosphonate* (**III.11a**). Viscous oil, yield 71%, ^1^H NMR (500 MHz, CDCl₃) δ 8.58 (d, *J* = 17.1 Hz, 1H), 8.56 (d, *J* = 2.7 Hz, 1H), 8.50 (dd, *J* = 9.1, 2.7 Hz, 1H), 7.52 (d, *J* = 9.1 Hz, 1H), 4.37-4.23 (m, 4H), 1.41 (t, *J* = 7.1 Hz, 6H); ^13^C NMR (126 MHz, CDCl₃) δ 158.44, 156.74 (d, *J* = 14.4 Hz), 151.46 (d, *J* = 6.4 Hz), 144.24, 128.52, 125.09, 120.86 (d, *J* = 196.1 Hz), 118.20, 117.89 (d, *J* = 14.7 Hz), 63.89 (d, *J* = 6.1 Hz), 16.40 (d, *J* = 6.3 Hz); ^31^P NMR (202 MHz, CDCl₃) δ 8.78. The NMR data are consistent with those reported in the literature [9]

*Diethyl (6-bromo-2-oxo-2H-chromen-3-yl)phosphonate* (**III.12a**). Viscous oil, yield 60%, ^1^H NMR (500 MHz, CDCl₃): δ 8.45 (d, J = 17.3 Hz, 1H), 7.76 – 7.74 (m, 2H), 7.29 – 7.27 (m, 2H), 4.36 – 4.24 (m, 4H), 1.41 (t, J = 6.9 Hz, 6H); ^13^C NMR (126 MHz, CDCl₃): δ 158.5 (d, *J* = 17.7 Hz), 148.0 (d, *J* = 10.4 Hz), 140.9, 135.6, 123.7, 122.33, 120.3 (d, *J* = 19.2 Hz), 118.5, 115.9, 115.78, 64.3 (d, *J* = 7.0 Hz), 16.3 (d, *J* = 7.0 Hz). ^31^P NMR (202 MHz, CDCl₃) δ 9.81. The NMR data are consistent with those reported in the literature [9].

**1.5 Synthesis of phosphine oxide derivative**

*Synthesis of 4-(diphenylphosphoryl)chroman-2-one* (**I.1**)

To a solution of coumarin-3-carboxylic acid (1.0 g, 5.26 mmol) in water (25 mL) diphenylphosphine oxide (1.06 g, 5.26 mmol) was added and the reactions were stirred vigorously. After a time of 4 h, the precipitated product was filtered off and dried under vacuum.

White solid, mp 265-268 ˚C, yield 92%, ^1^H NMR (500 MHz, CDCl_3_) δ 8.05 – 7.37 (m, 11H), 7.19 – 6.57 (m, 3H), 4.29 – 3.94 (m, 1H), 3.47 – 3.32 (m, 1H), 2.87 (ddd, *J* = 26.3, 13.1, 7.4 Hz, 1H); ^13^C NMR (126 MHz, DMSO-*d*_6_) δ 166.08, 152.53, 132.28 (d, *J*=14.2 Hz), 131.92, 131.28, 130.96, 130.92, 130.65, 128.83, 128.35 (d, *J*=3.8 Hz), 129.15, 128.90, 128.54, 123.49, 117.99, 116.82, 42.68, 35.25, 31.25. ^31^P (202 MHz, CDCl_3_) δ 33.04. The NMR data are consistent with the values reported in the literature [10].

*Synthesis of allyldiphenylphosphine oxide* (**I.10**)

The compound was obtained according to the literature in a two-step reaction involving the activation of HP(O)Ph_2_ with anhydrous Tf₂O in toluene at room temperature, followed by reaction with a Grignard reagent in the presence of DMSO (at 60°C) [11]. The product was isolated after extraction and purified by column chromatography.

White solid, mp 100-103˚C, yield 52%, ^1^H NMR (500 MHz, CDCl_3_) δ 7.78-7.72 (m, 4H), 7.54-7.45 (m, 6H), 5.86-5.77 (m, 1H), 5.19-5.13 (m, 2H), 3.18-3.13 (m, 2H). ^13^C NMR (126 MHz, CDCl_3_) δ 132.8, 132.0, 131.8 (d, *J* = 3.6 Hz), 131.0 (d, *J* = 9.1 Hz), 128.6 (d, *J* = 10.9 Hz), 127.0 (d, *J* = 9.1 Hz), 121.0 (d, *J* = 11.8 Hz), 36.0 (d, *J* = 69.0 Hz). ^31^P NMR (202 MHz, CDCl_3_) δ 29.74. The NMR data are consistent with the values reported in the literature [11].

*Synthesis of allyl 2-(diphenylphosphoryl)acetate* (**I.12**)

500 mg of 2-(diphenylphosphoryl)acetic acid (1.92 mmol), 2.0 ml of allyl alcohol, and Oxone (0.2 equiv., 118 mg) were placed in a Schlenk flask. The mixture was heated at 60°C for 12 hours. After this time, the alcohol was evaporated and the product was crystallized in a hexane/DCM mixture.

White solid, yield 88%, ^1^H NMR (500 MHz, CDCl_3_) δ 7.85-7.81 (m, 4H), 7.60-7.50 (m, 6H), 5.72-5.66 (m, 1H), 5.21-5.14 (m, 2H), 4.49-4.47 (m, 2H), 3.56 (d, *J* = 14.8 Hz, 2H); ^13^C NMR (126 MHz, CDCl_3_) δ 165.8 (d, *J* = 5.4 Hz), 132.9, 131.2 (d, *J* = 3.6 Hz), 131.1 (d, *J* = 9.1 Hz), 128.7, 128.6, 118.7, 66.1 39.2 (d, *J* = 60.0 Hz). ^31^P NMR (202 MHz, CDCl_3_) δ 26.56. Anal. Calcd for C_17_H_17_O_3_P; C 68.00; H 5.71; found C 68.01; H 5.70.

**2. Physicochemical properties and in silico ADME/PK prediction**

Table S1. Computed physicochemical properties.

| **Comp.** | **M.W.** | **NA** | **Fsp^3^** | **HBA** | **HBD** | **MR** | **TPSA** | **i-LogP** | **X-LogP3** | **W-LogP** | **M-LogP** | **Silicos-IT Log P** | **Av.**  **LogP** | **ESOL** **LogS** | **Ali**  **LogS** | **Silicos-IT** **LogSw** | **Lipinski** | **Ghose** | **Veber** | **Egan** | **Muegge** |
| --- | --- | --- | --- | --- | --- | --- | --- | --- | --- | --- | --- | --- | --- | --- | --- | --- | --- | --- | --- | --- | --- |
| **II.20** | 146.14 | 11 | 0.00 | 2 | 0 | 42.40 | 30.21 | 1.75 | 1.39 | 1.79 | 1.65 | 2.50 | 1.82 | -2.29 | -1.63 | -3.59 | 0 | 2 | 0 | 0 | 1 |
| **I.8** | 190.15 | 14 | 0.00 | 4 | 1 | 49.40 | 67.51 | 1.19 | 2.20 | 1.49 | 1.22 | 1.81 | 1.58 | -2.87 | -3.25 | -2.99 | 0 | 0 | 0 | 0 | 1 |
| **I.9** | 230.22 | 17 | 0.08 | 4 | 0 | 62.90 | 56.51 | 2.51 | 2.62 | 2.14 | 1.99 | 3.01 | 2.45 | -3.09 | -3.46 | -4.16 | 0 | 0 | 0 | 0 | 0 |
| **I.3** | 280.27 | 21 | 0.06 | 4 | 0 | 80.40 | 56.51 | 2.69 | 3.87 | 3.29 | 2.82 | 4.10 | 3.35 | -4.25 | -4.75 | -5.82 | 0 | 0 | 0 | 0 | 0 |
| **I.13** | 260.24 | 19 | 0.14 | 5 | 0 | 69.40 | 65.74 | 2.46 | 2.59 | 2.14 | 1.69 | 3.06 | 2.39 | -3.14 | -3.62 | -4.28 | 0 | 0 | 0 | 0 | 0 |
| **I.6** | 309.11 | 18 | 0.08 | 4 | 0 | 70.60 | 56.51 | 2.78 | 3.31 | 2.90 | 2.65 | 3.69 | 3.07 | -3.99 | -4.10 | -4.99 | 0 | 0 | 0 | 0 | 0 |
| **I.5** | 388.01 | 19 | 0.08 | 4 | 0 | 78.30 | 56.51 | 3.07 | 4.00 | 3.66 | 3.30 | 4.38 | 3.68 | -4.89 | -4.80 | -5.79 | 0 | 0 | 0 | 0 | 0 |
| **II.11** | 218.21 | 16 | 0.17 | 4 | 0 | 58.57 | 56.51 | 2.08 | 2.34 | 1.97 | 1.80 | 2.65 | 2.17 | -2.93 | -3.17 | -4.10 | 0 | 0 | 0 | 0 | 0 |
| **II.7** | 232.23 | 17 | 0.23 | 4 | 0 | 63.38 | 56.51 | 2.40 | 2.77 | 2.36 | 2.07 | 2.85 | 2.49 | -3.26 | -3.61 | -4.13 | 0 | 0 | 0 | 0 | 0 |
| **II.18** | 234.20 | 17 | 0.17 | 5 | 1 | 59.73 | 76.74 | 2.09 | 1.29 | 0.94 | 0.97 | 2.04 | 1.47 | -2.28 | -2.50 | -3.54 | 0 | 0 | 0 | 0 | 0 |
| **II.2** | 266.68 | 18 | 0.23 | 4 | 0 | 68.17 | 56.51 | 2.12 | 2.92 | 2.58 | 2.33 | 3.53 | 2.70 | -3.41 | -3.77 | -5.13 | 0 | 0 | 0 | 0 | 0 |
| **II.4** | 260.29 | 19 | 0.33 | 4 | 0 | 72.99 | 56.51 | 2.96 | 3.66 | 3.00 | 2.59 | 3.60 | 3.16 | -3.82 | -4.54 | -4.94 | 0 | 0 | 0 | 0 | 0 |
| **II.16** | 328.40 | 24 | 0.40 | 4 | 0 | 96.55 | 56.51 | 3.93 | 5.63 | 4.72 | 3.70 | 5.26 | 4.65 | -5.20 | -6.58 | -6.19 | 0 | 0 | 0 | 0 | 1 |
| **II.19** | 328.40 | 24 | 0.50 | 4 | 0 | 94.91 | 56.51 | 3.32 | 5.45 | 4.41 | 3.78 | 4.29 | 4.25 | -5.35 | -6.39 | -5.46 | 0 | 0 | 0 | 0 | 1 |
| **II.15** | 280.27 | 21 | 0.06 | 4 | 0 | 78.25 | 56.51 | 2.69 | 3.47 | 3.00 | 2.86 | 3.79 | 3.16 | -4.06 | -4.34 | -6.22 | 0 | 0 | 0 | 0 | 0 |
| **II.17** | 142.24 | 10 | 0.78 | 1 | 1 | 46.06 | 20.23 | 2.64 | 2.65 | 2.36 | 2.39 | 2.07 | 2.42 | -2.13 | -2.70 | -1.79 | 0 | 1 | 0 | 0 | 2 |
| **menthol** | 156.27 | 11 | 1.00 | 1 | 1 | 49.23 | 20.23 | 2.54 | 3.40 | 2.44 | 2.45 | 2.06 | 2.58 | -2.88 | -3.50 | -1.48 | 0 | 1 | 0 | 0 | 2 |
| **I.1** | 348.33 | 25 | 0.10 | 3 | 0 | 99.49 | 53.18 | 2.57 | 3.48 | 3.73 | 3.51 | 4.10 | 3.48 | -4.53 | -4.28 | -7.64 | 0 | 0 | 0 | 0 | 0 |
| **III.9a** | 312.25 | 21 | 0.36 | 6 | 0 | 79.73 | 84.78 | 2.95 | 1.93 | 2.69 | 1.09 | 2.27 | 2.19 | -2.95 | -3.33 | -4.80 | 0 | 0 | 0 | 0 | 0 |
| **III.11a** | 327.23 | 22 | 0.31 | 7 | 0 | 82.06 | 121.37 | 1.98 | 1.79 | 2.59 | 0.45 | 0.10 | 1.38 | -2.94 | -3.96 | -4.05 | 0 | 0 | 0 | 0 | 0 |
| **III.12a** | 361.13 | 20 | 0.31 | 5 | 0 | 80.9 | 75.55 | 2.70 | 2.65 | 3.45 | 2.04 | 2.90 | 2.75 | -3.79 | -3.89 | -5.50 | 0 | 0 | 0 | 0 | 0 |
| **I.10** | 242.25 | 17 | 0.07 | 1 | 0 | 74.76 | 26.88 | 2.46 | 3.14 | 3.19 | 3.44 | 3.74 | 3.19 | -3.58 | -3.37 | -5.79 | 0 | 0 | 0 | 0 | 0 |
| **I.12** | 300.29 | 21 | 0.12 | 3 | 0 | 85.66 | 53.18 | 2.65 | 3.06 | 2.73 | 2.86 | 3.56 | 2.97 | -3.59 | -3.84 | -5.87 | 0 | 0 | 0 | 0 | 0 |
| **I.14** | 184.19 | 13 | 0.33 | 4 | 0 | 47.00 | 52.60 | 2.46 | 1.42 | 0.83 | 1.06 | 1.57 | 1.47 | -1.35 | -2.13 | -1.37 | 0 | 0 | 0 | 0 | 1 |
| **M.W. –** molecular weight, NA – number of heavy atoms, **Fsp^3^** – fraction of sp^3^ carbons, **HBA –** number of H-bond acceptors, **HBD –** number of H-bond donors, **MR –** Molar Refractivity, **i-LogP**, **X-LogP3**, **W-LogP**, **M-LogP**, **Silicos-IT LogP** **–** logP value predicted with corresponding algorithms, **Av. LogP** – average logP value, **ESOL LogS**, **Ali LogS**, **Silicos-IT LogSw** – logS values predicted with corresponding algorithms, **Lipinski**, **Ghose** , **Veber**, **Egan**, **Muegge** number of violation for corresponding drug‑likeness filter | | | | | | | | | | | | | | | | | | | | | |

**Table S2**. *In silico* prediction of pharmacokinetic properties.

| **Compound** | **Formula** | **GI**  **absorption** | **BBB**  **permeation** | **P-glycoprotein** **substrate** | **CYP3A4 inhibition** | **CYP2D6 inhibition** | **CYP2C9 inhibition** | **CYP2C19**  **inhibition** | **CYP1A2 inhibition** | **log Kp (cm/s)** |
| --- | --- | --- | --- | --- | --- | --- | --- | --- | --- | --- |
| **II.20** | C_9_H_6_O_2_ | High | + | - | - | - | - | - | + | -6,2 |
| **I.8** | C_10_H_6_O_4_ | High | + | - | - | - | - | - | + | -5,9 |
| **I.9** | C_13_H_10_O_4_ | High | + | - | - | - | - | + | + | -5,84 |
| **I.3** | C_17_H_12_O_4_ | High | + | - | - | - | + | + | + | -5,26 |
| **I.13** | C_14_H_12_O_5_ | High | + | - | - | - | - | + | + | -6,05 |
| **I.6** | C_13_H_9_BrO_4_ | High | + | - | - | - | + | + | + | -5,84 |
| **I.5** | C_13_H_8_Br_2_O_4_ | High | + | - | - | - | + | + | + | -5,83 |
| **II.11** | C_12_H_10_O_4_ | High | + | - | - | - | - | - | + | -5,97 |
| **II.7** | C_13_H_12_O_4_ | High | + | - | - | - | - | + | + | -5,75 |
| **II.18** | C_12_H_10_O_5_ | High | - | - | - | - | - | - | + | -6,81 |
| **II.2** | C_13_H_11_ClO_4_ | High | + | - | - | - | - | + | + | -5,85 |
| **II.4** | C_15_H_16_O_4_ | High | + | - | - | - | + | + | + | -5,29 |
| **II.16** | C_20_H_24_O_4_ | High | + | - | + | - | + | + | + | -4,31 |
| **II.19** | C_20_H_24_O_4_ | High | + | - | - | - | + | + | - | -4,43 |
| **II.15** | C_17_H_12_O_4_ | High | + | - | - | - | + | + | + | -5,55 |
| **II.17** | C_9_H_18_O | High | + | - | - | - | - | - | - | -5,29 |
| **menthol** | C_10_H_20_O | High | + | - | - | - | - | - | - | -4,84 |
| **I.1** | C_21_H_17_O_3_P | High | + | - | + | - | + | + | + | -5,95 |
| **III.9a** | C_14_H_17_O_6_P | High | - | - | - | - | + | + | + | -6,83 |
| **III.11a** | C_13_H_14_NO_7_P | High | - | - | - | - | - | + | - | -7,03 |
| **III.12a** | C_13_H_14_BrO_5_P | High | + | - | - | - | + | + | + | -6,62 |
| **I.10** | C_15_H_15_OP | High | + | - | - | + | - | + | + | -5,55 |
| **I.12** | C_17_H_17_O_3_P | High | + | - | - | + | - | + | + | -5,96 |
| **I.14** | C_9_H_12_O_4_ | High | + | - | - | - | - | - | - | -6,42 |
| **GI absorption –** gastrointestinal absorption determined on the basis of polarity and lipophilicity parameters: WlogP and TPSA ; **BBB permeation –** high probability of a good BBB crossing determined on the basis of polarity and lipophilicity parameters (+ yes, - no); **P-glycoprotein substrate. –** classified as a potential substrate for P-glycoprotein efflux pump (+ yes, - no); **CYP inhibition. –** classified as a potential inhibitor of a given CYP (+ yes, - no); **log Kp–** skin permeation [cm/s] | | | | | | | | | | |

**3. Molecular docking (validation and additional results)**

The 3D structures of investigated compounds were sketched and optimized with the Amber10:EHT forcefield using Molecular Operating Environment (MOE), 2022.02 software [12]. As target proteins, X-ray structures of RhlR (PDB code: 7R3J), PqsR (PDB code: 4JVI), LasR (PDB code: 2UV0), and CviR (PDB code: 3QP5), obtained from Protein Data Bank (<https://www.rcsb.org/> , accessed on 14 December 2025) were used. Proteins structures were prepared using the MOE “QuickPrep” option, including the correction of structural errors, protonation, calculation of partial charges, tethering active site atoms, and fixing atoms farther than 8Å from the original ligand, completed with energy minimization in the Amber10:EHT forcefield. For the docking calculation, all water molecules were omitted. The two-step docking procedure implemented in MOE was used: first, using the “Triangle Matcher” placement method and London dG scoring function (GBVI/WSA dG s.f. in the case of RhlR), 250 best-fitted ligand poses were selected and were further subjected to rigid receptor refinement, which optimized the ligand conformation using molecular mechanics and rescored them with the alphaHB scoring function, leaving the 10 top-rated poses. The visualization and analysis of the obtained results were performed with MOE software.

The above methodology was selected from various combinations of scoring functions and placement methods implemented in MOE, based on validation using redocking and cross-validation. This approach enabled near-perfect reproduction of the native ligand pose and provided the most accurate prediction of binding poses for other compounds in the cross-validation procedure. The validation results for top-ranked and best fitted poses are presented in **Tables S3-S6**.

Accurate reproduction of ligand positioning within the binding pocket does not necessarily correlate with the performance of a scoring function. Moreover, the alphaHB scoring function used in this study is a sum of two terms: one describing the geometric complementarity between the ligand and the binding site, and a second accounting for hydrogen-bonding interactions involving all ligand atoms. Consequently, alphaHB values cannot be directly interpreted as complex formation energies expressed in kcal/mol. For this reason, additional docking calculations were performed for compounds with experimentally determined IC_50_ or Kd values retrieved from the ChEMBL database ( <https://www.ebi.ac.uk/chembl/> , accessed on 14 December 2025) in order to assess the ability of the scoring function to discriminate between weak and strong binders. These analyses revealed statistically significant correlations between biological activity against the LasR and PqsR enzymes and the alphaHB scoring function, with Pearson correlation coefficients of −0.24 and −0.62, respectively (Figures S1 and S2).

**Table S3**. Cross walidation results for **LasR**

| PDB code of the reference protein-ligand complex | RMSD value of the ligand docked with the described method | |
| --- | --- | --- |
|  | First pose | Best pose (out of 10) |
| **3IX3/2UV0** | **0.81** | **0.68** |
| 3IX4 | 2.50 | 0.82 |
| 3IX8 | 1.11 | 1.11 |
| 3JPU | 1.96 | 1.66 |
| 6D6B | 2.79 | 0.99 |
| 6D6C | 1.02 | 0.97 |
| 6D6D | 2.91 | 1.12 |
| 6D6L | 8.52 | 1.59 |
| 6D6M | 2.07 | 1.90 |
| 6D6N | 9.35 | 1.65 |
| 6D6O | 9.27 | 1.70 |
| 6D6P | 9.06 | 8.26 |
| 6MWH | 2.63 | 2.53 |
| 6MWL | 2.50 | 2.20 |
| 6MWW | 2.46 | 2.45 |
| 6MWZ | 5.30 | 5.10 |
| Mean RMSD: | **4.02** | **2.17** |

**Table S4**. Cross walidation results for PqsR

| PDB code of the reference protein-ligand complex | RMSD value of the ligand docked with the described method | |
| --- | --- | --- |
|  | First pose | Best pose (out of 10) |
| **4JVI.A** | **2.11** | **0.51** |
| 4JVD | 2.66 | 2.66 |
| 6B8A | 2.78 | 1.86 |
| 6Q7U | 3.51 | 2.57 |
| 6Q7V | 3.85 | 1.64 |
| 6Q7W | 2.76 | 1.47 |
| 6TPR | 4.44 | 2.24 |
| 6YIZ | 3.65 | 2.32 |
| 6YZ3 | 2.83 | 1.86 |
| 6Z07 | 3.42 | 2.60 |
| 6Z17 | 6.91 | 1.68 |
| 6Z5K | 2.94 | 1.17 |
| 7NBW | 3.98 | 1.29 |
| 7O2T | 7.99 | 2.95 |
| 7O2U | 8.71 | 2.80 |
| 7P4U | 6.66 | 1.38 |
| 7QA0 | 2.59 | 2.60 |
| 7QA3 | 3.6 | 2.56 |
| 7QAV | 2.68 | 2.58 |
| 8Q5K | 3.16 | 3.07 |
| 8Q5L | 3.04 | 3.04 |
| **Mean RMSD:** | **4.01** | **2.14** |

**Table S5**. Cross-validation results of docking to CviR protein.

| PDB code of the reference protein-ligand complex | RMSD value of the ligand docked with the described method | |
| --- | --- | --- |
|  | First pose | Best pose (out of 10) |
| **3QP5** | **0.95** | **0.95** |
| 3QP1 | 1.18 | 0.71 |
| 3QP2 | 1.78 | 0.76 |
| 3QP4 | 1.11 | 1.11 |
| 3QP6 | 0.99 | 0.80 |
| 3QP8 | 1.38 | 1.22 |
| **Mean RMSD:** | **1.23** | **0.92** |

**Table S6**. Cross-validation results of docking to RhiR protein.

| PDB code of the reference protein-ligand complex | RMSD value of the ligand docked with the described method | |
| --- | --- | --- |
|  | First pose | Best pose (out of 10) |
| **7R3J** | **2.17** | **1.54** |
| 8B4A | 2.4 | 0.62 |
| Mean RMSD: | 2.31 | 1.08 |

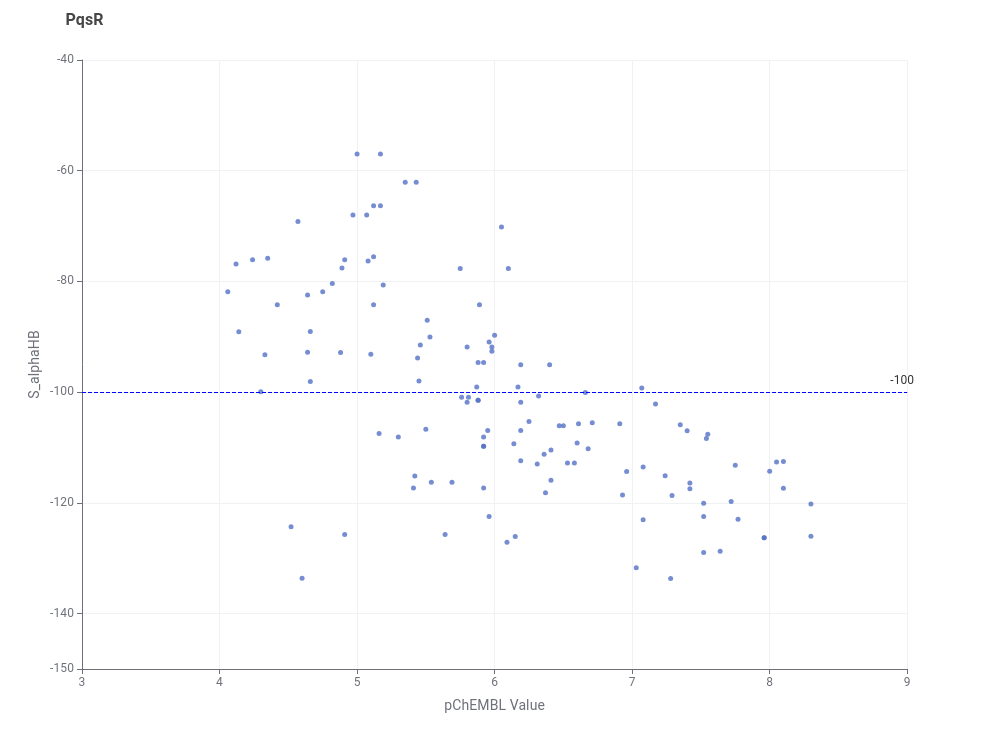

**Figure S1.** Relationship between alphaHB docking scoring function values (vertical axis) and the negative logarithm of IC₅₀ or Kd measured against the PqsR protein (pChEMBL value, horizontal axis). Molecular structures and bioactivity data were retrieved from the ChEMBL database (<https://www.ebi.ac.uk/chembl/explore/target/CHEMBL2424500>), accessed on 14 December 2025.

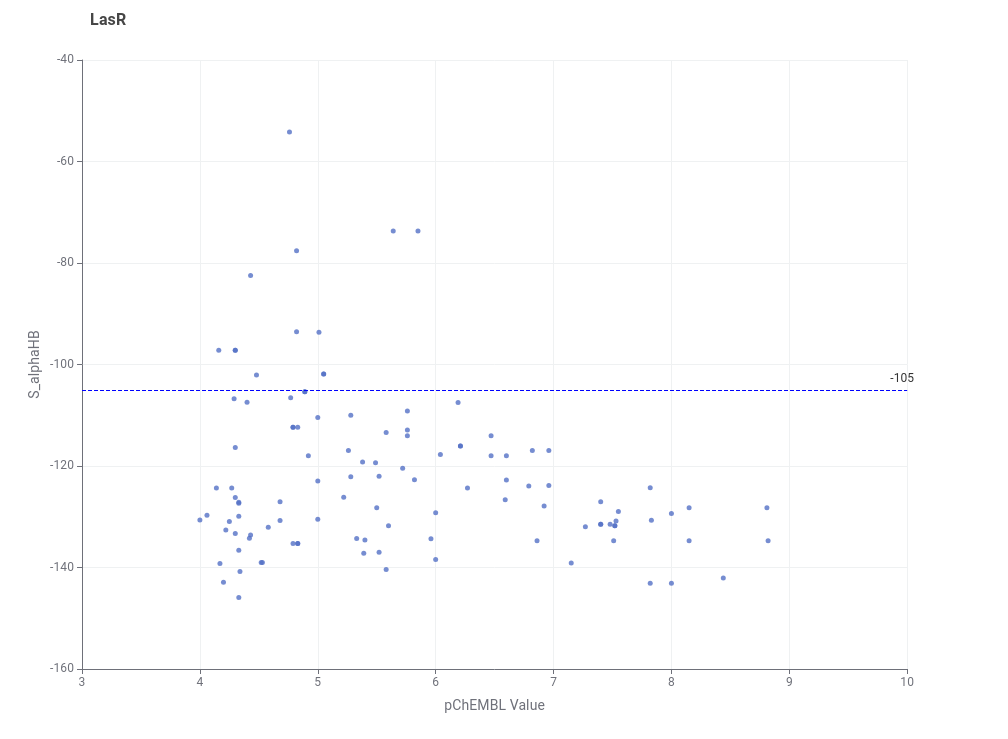

**Figure S2.** Relationship between alphaHB docking scoring function values (vertical axis) and the negative logarithm of IC₅₀ or Kd measured against the LasR protein (pChEMBL value, horizontal axis). Molecular structures and bioactivity data were retrieved from the ChEMBL database (<https://www.ebi.ac.uk/chembl/explore/target/CHEMBL1075207>) , accessed on 14 December 2025.

**5. NMR Spectra**

^1^H NMR of allyl 6,8-dibromo-2-oxo-2H-chromene-3-carboxylate (**I.5**)

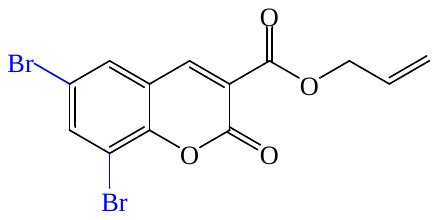

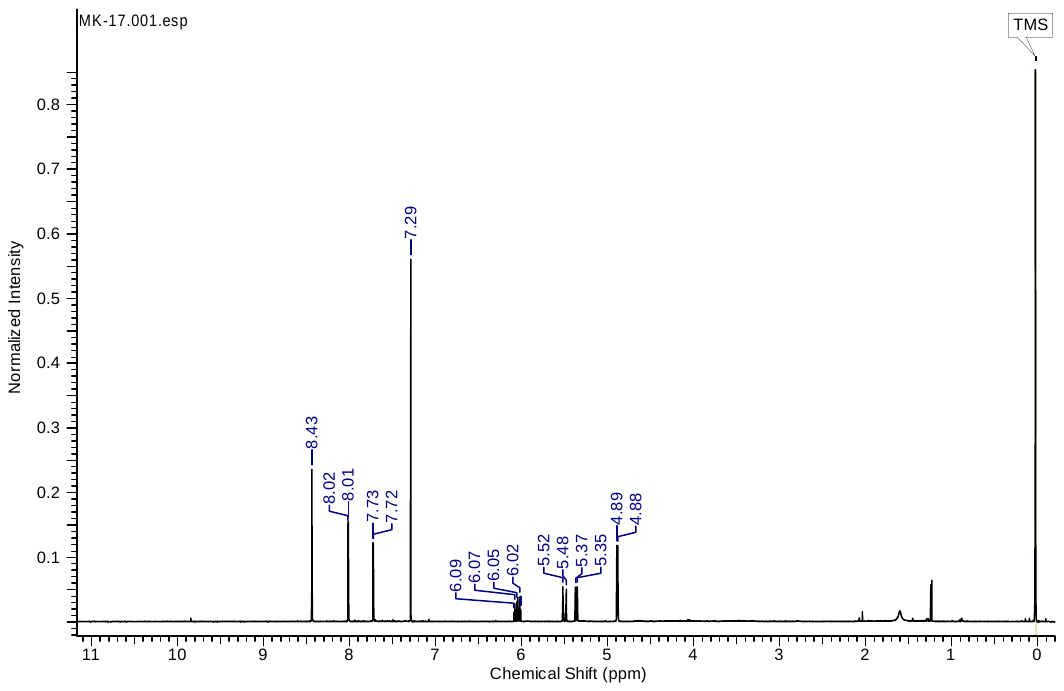

^13^C NMR of allyl 6,8-dibromo-2-oxo-2*H*-chromene-3-carboxylate (**I.5**)

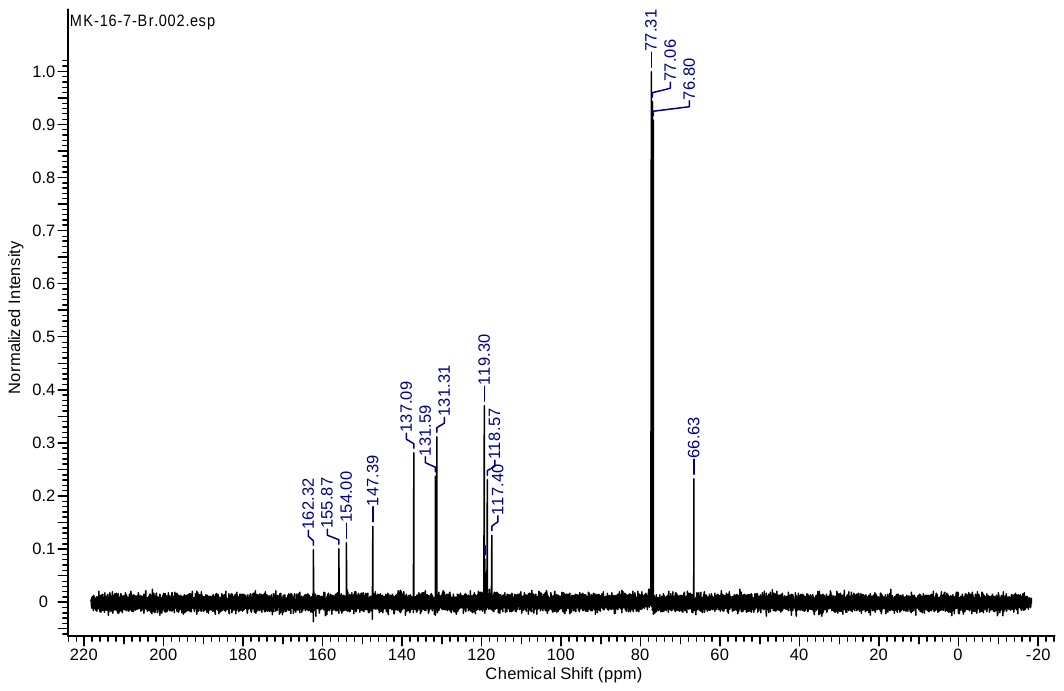

^1^H NMR of 3-chloropropyl 2-oxo-2*H*-chromene-3-carboxylate (**II.2**)

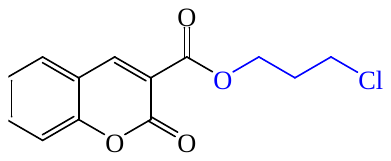

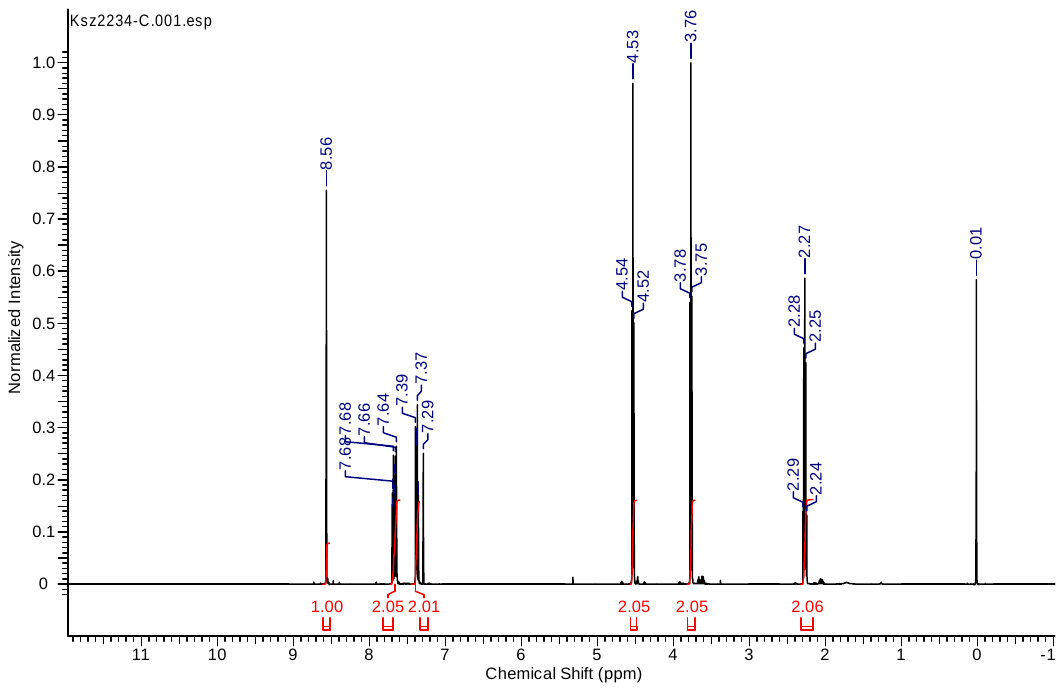

^13^C NMR of 3-chloropropyl 2-oxo-2*H*-chromene-3-carboxylate (**II.2**)

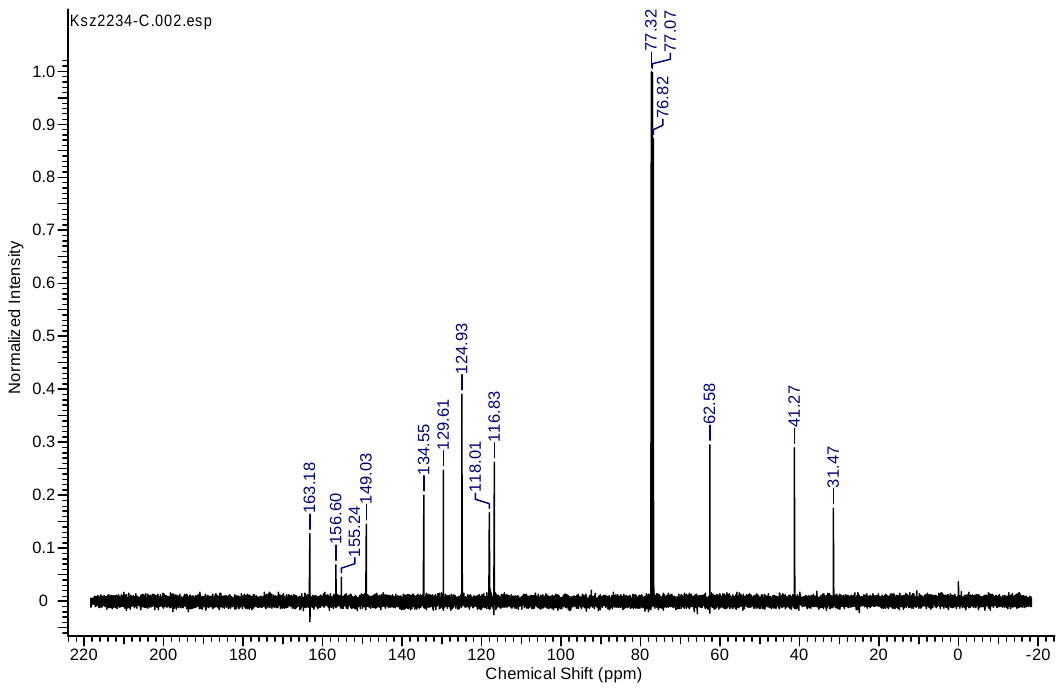

^1^H NMR of 3,7-dimethyloct-6-en-1-yl 2-oxo-2*H*-chromene-3-carboxylate (**II.16**)

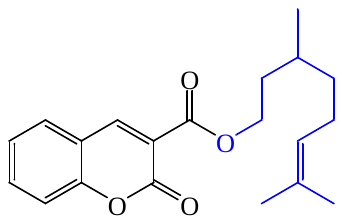

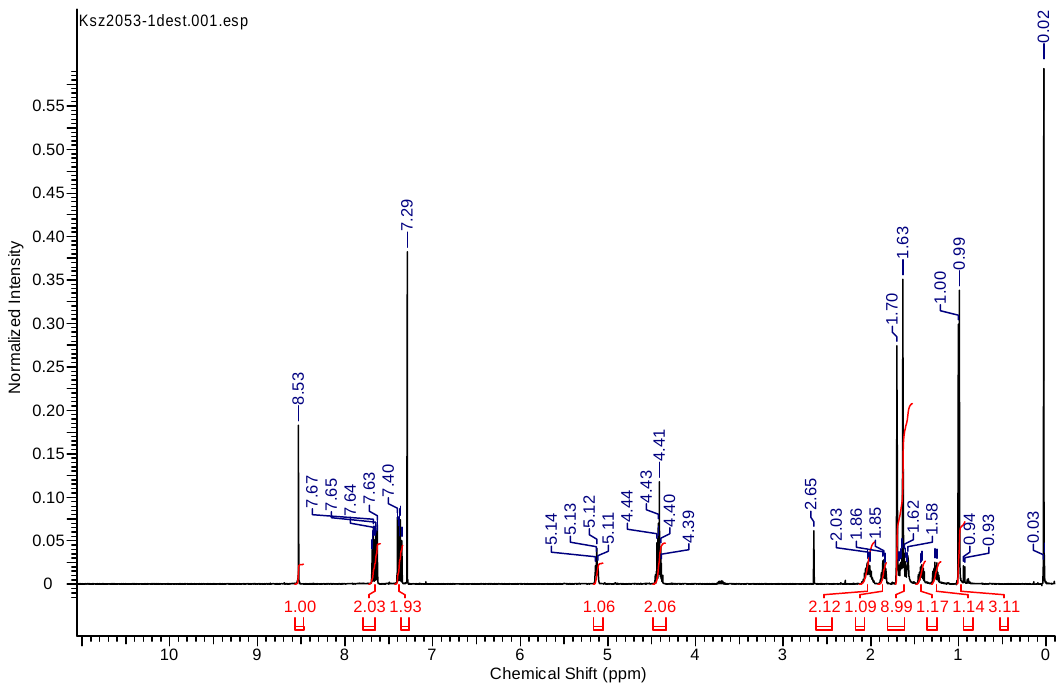

^13^C NMR of *3*,7-dimethyloct-6-en-1-yl 2-oxo-2*H*-chromene-3-carboxylate (**II.16**)

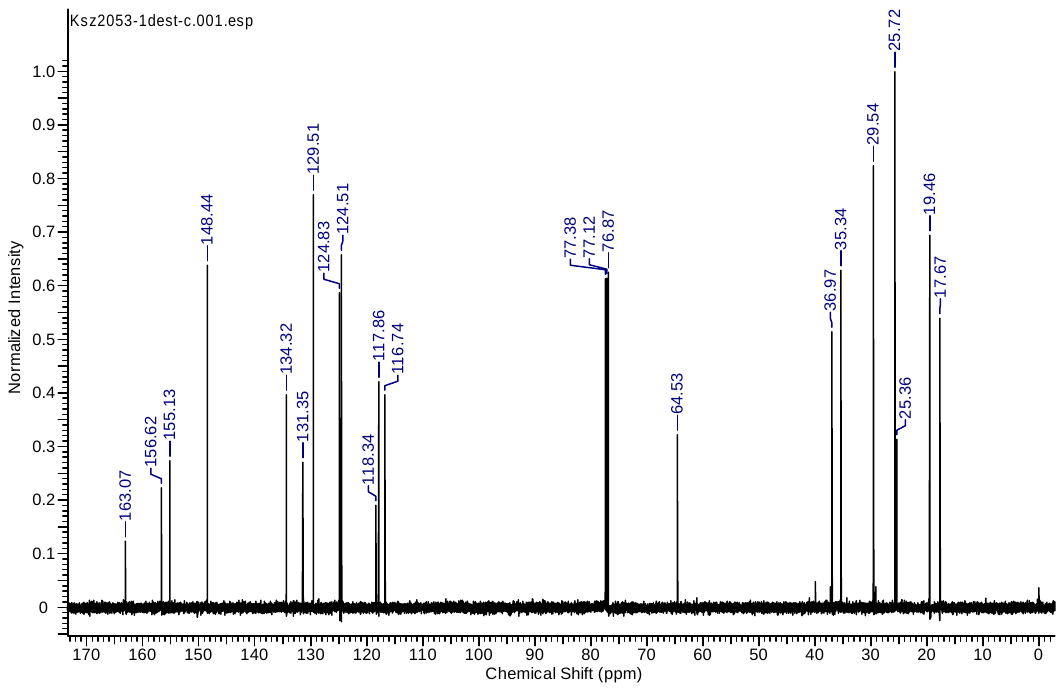

^1^H NMR of allyl 2-(diphenylphosphoryl)acetate (**I.12**)

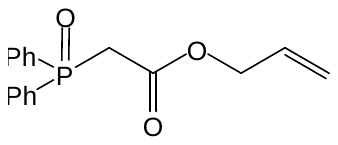

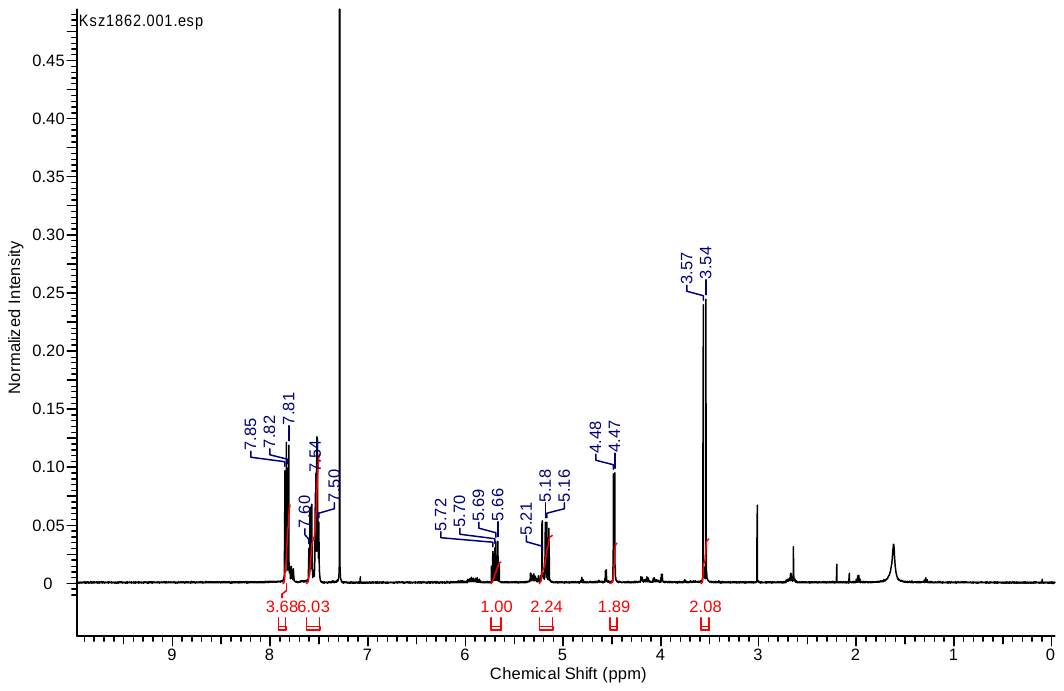

^13^C NMR of allyl 2-(diphenylphosphoryl)acetate (**I.12**)

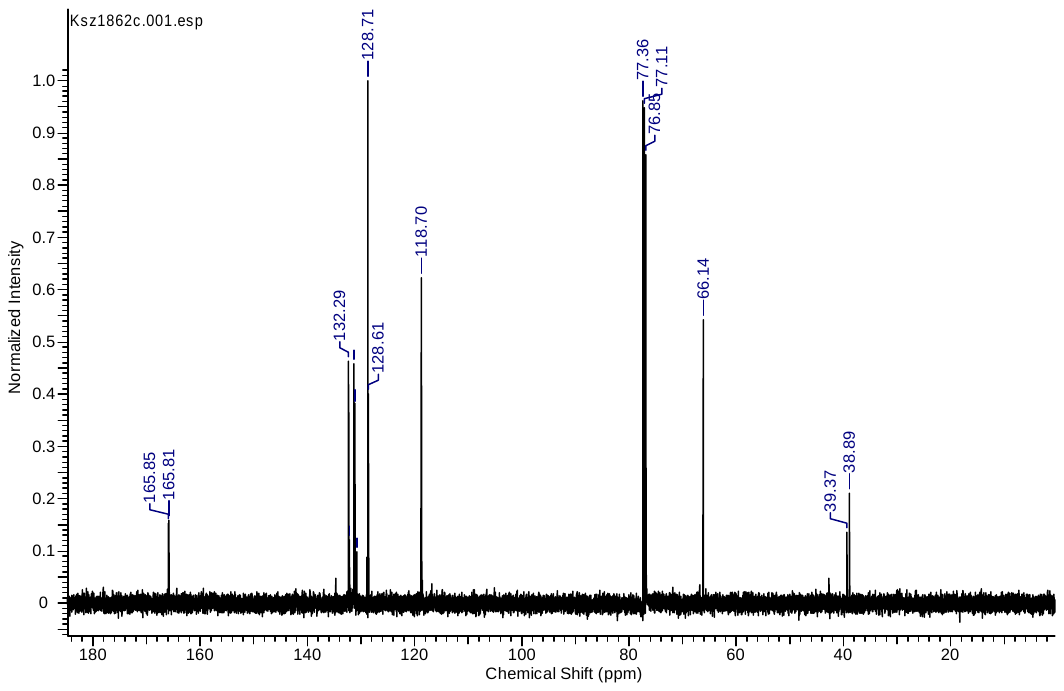

^31^P NMR of allyl 2-(diphenylphosphoryl)acetate (**I.12**)

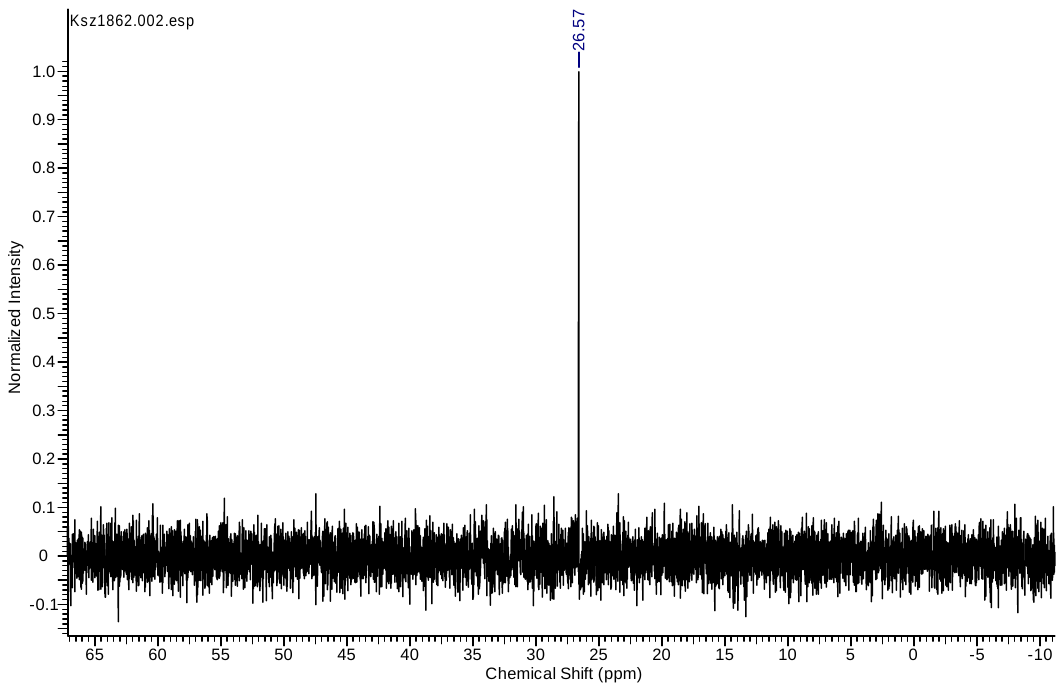
References:

[1] F. Mesiti, A. Gaspar, D. Chavarria, A. Maruca, R. Rocca, E.G. Martins, S. Barreiro, R. Silva, C. Fernandes, S. Gul, O. Keminer, S. Alcaro, F. Borges, Mapping Chromone-3-Phenylcarboxamide Pharmacophore: Quid Est Veritas?, J. Med. Chem. 64(15) (2021) 11169–11182. https://doi.org/10.1021/acs.jmedchem.1c00510.

[2] Sonam, V.N. Shinde, A. Kumar, KPF₆-mediated esterification and amidation of carboxylic acids, J. Org. Chem. 87(5) (2022) 2651–2661. https://doi.org/10.1021/acs.joc.1c02611.

[3] K. Nachimuthu, J.L. Nallasivam, Palladium-catalyzed formal [3+2] cycloadditions to access spirocyclopentane-2-oxindole fused chromanones, quinolinones, and thiochromones, Chem. Asian J. 20(20) (2025) e202500550. https://doi.org/10.1002/asia.202500550.

[4] N. Das, S. Borgayary, R.R. Wary, P. Kalita, Metal-free solid base catalysis: Boron-doped graphitic carbon nitride for the efficient synthesis of ethyl coumarin-3-carboxylate, Appl. Catal. A: Gen. 683 (2024) 119827. <https://doi.org/10.1016/j.apcata.2024.119827>.

[5] K. Szwaczko, P. Strzyga-Łach, M. Struga, E. Kiernozek-Kalińska, K. Szafrański, A. Skiba, A. Płazińska, A. Skalicka-Woźniak, A. Bielenica, Design, Synthesis, Structure–Activity Relationships, and Preliminary Anticancer Properties of Menthol-Modified Coumarin Esters and 3,4-Dihydrocoumarin Derivatives, ACS Omega 10(40) (2025) 46418–46434. <https://doi.org/10.1021/acsomega.5c01784>.

[6] S. Kimura, N. Saito, A stereocontrolled total synthesis of (±)-saframycin A, Tetrahedron 74(34) (2018) 4504–4514. https://doi.org/10.1016/j.tet.2018.07.017.

[7] X. He, Y. Shang, Y. Zhou, Z. Yu, G. Han, W. Jin, J. Chen, Synthesis of coumarin-3-carboxylic esters via FeCl₃-catalyzed multicomponent reaction of salicylaldehydes, Meldrum’s acid and alcohols, Tetrahedron 71(5) (2015) 863–868. https://doi.org/10.1016/j.tet.2014.12.042.

[8] R.N. Ghoghari, A.R. Patel, P.P. Patel, K.H. Chikhalia, Copper-catalyzed decarboxylative phosphorylation of coumarin-3-carboxylic acids, Synlett 36(10) (2025) 1391–1396. https://doi.org/10.1055/s-0043-1773533.

[9] A. Bojilova, R. Nikolova, C. Ivanov, N.A. Rodios, A. Terzis, C.P. Raptopoulou, A comparative study of the interaction of salicylaldehydes with phosphonoacetates under Knoevenagel reaction conditions: Synthesis of 1,2-benzoxaphosphorines and their dimers, Tetrahedron 52(38) (1996) 12597–12612. https://doi.org/10.1016/0040-4020(96)00748-X.

[10] G. Brahmachari, Catalyst- and additive-free decarboxylative C-4 phosphorylation of coumarin-3-carboxylic acids at ambient conditions, Adv. Synth. Catal. 362(23) (2020) 5411–5421. <https://doi.org/10.1002/adsc.202001054>.

[11] D.-W. Shi, M. Li, R.-J. Yang, X.-Y. Zhao, T. Zhang, J. Huangfu, L. Xu, K. Wang, Y.-X. Ma, B. Yang, Tf_2_O/DMSO-promoted umpolung phosphorylation for C(sp2)–P or C(sp3)–P bond formation, J. Org. Chem. 90 (2025) 5578–5585. <https://doi.org/10.1021/acs.joc.5c00262>

[12] Molecular Operating Environment (MOE). 2022.02 Chemical Computing Group ULC; Molecular Operating Environment (MOE): Montreal, QC, Canada, 2023
